# Probing Mitochondrial Bioenergetics Through Optical Fluctuations

**DOI:** 10.64898/2026.12.09.772556

**Authors:** Ekaterina O. Zorikova, Reinat Nevo, Roman Kamyshinsky, Sharon G. Wolf, Shahar Seifer, Arina Dalaloyan, Ilya A. Kalinin, Semyon V. Nesterov, Michael Elbaum

**Affiliations:** Department of Chemical and Biological Physics, Weizmann Institute of Science, Rehovot 7610001, Israel; Department of Biomolecular Sciences, Weizmann Institute of Science, Rehovot 7610001, Israel; Moscow Center for Advanced Studies, Moscow 123592, Russia; Department of Chemical Research Support, Weizmann Institute of Science, Rehovot 7610001, Israel

## Abstract

Mitochondrial ATP synthesis is driven by the proton-motive force across a highly dynamic inner membrane. This entails both electrostatic and pH gradients across the inner mitochondrial membranes, involving both the electron transport chain and ATP synthase. While these are extensively described in an environmentally responsive steady state, we ask here whether this biochemical activity generates optical fluctuations reflecting the organelle’s energetic state. We address this question by tracking the optical fluctuations of individual isolated mitochondria using interference reflection microscopy combined with independent measurements of pH-sensitive fluorescence lifetimes and membrane potential. The dynamic response to metabolic energization varies across media with different osmolarities, and collective fluctuations are lower after proton-gradient dissipation than under succinate-supported conditions. We propose that local proton distribution, membrane morphology, and osmotic water balance couple to drive these observable fluctuations. This approach provides a quantitative optical readout of mitochondrial responses to bioenergetic perturbations in small-volume samples.

## Introduction

Mitochondrial ATP synthesis relies on the proton-motive force generated across the inner mitochondrial membrane (IMM) (1). The IMM adapts dynamically to metabolic state (2), and cristae organization influences respiratory efficiency (3). Conversely, the respiratory machinery shapes the membrane: ATP synthase dimers induce curvature (4, 5), while OPA1 and the MICOS complex regulate cristae architecture (6, 7). Buzhynskyy, Sens, and colleagues documented ATP synthase dimer rows in native inner membranes (8). Electron cryotomography subsequently visualized these rows along curved cristae edges in yeast (9), while simulations indicated that dimer association can reduce membrane elastic energy (9, 10). Local differences in membrane potential and pH also exist within individual mitochondria (11, 12). These observations connect energy conversion to membrane organization and motivate the search for dynamic physical signatures of mitochondrial activity.

The physics of active membranes provides a basis for such a connection. Prost and Bruinsma, followed by Ramaswamy, Toner, and Prost, described how forces generated by active membrane proteins can drive nonequilibrium shape fluctuations; Lacoste and Lau subsequently incorporated stochastic pump dynamics (13–15). Experiments by Manneville, Bassereau, Lévy, and colleagues showed that activating bacteriorhodopsin enhances shape fluctuations in reconstituted giant vesicles (16, 17), while related experiments demonstrated ATP-dependent enhancement with Ca²⁺-ATPase (18). El Alaoui Faris, Lacoste, Joanny, and colleagues further associated activity-dependent changes in the spatial fluctuation spectrum with reduced effective membrane tension (19). Together, these studies establish a physical precedent for coupling membrane-protein activity to membrane fluctuations.

A complementary route links membrane deformation to local chemistry and lipid packing. Khalifat, Fournier, Angelova, and colleagues induced reversible cristae-like invaginations by delivering acid locally to cardiolipin-containing vesicles (20). Further experiments and theory linked chemically induced deformation to leaflet density, spontaneous curvature, and intermonolayer friction (21, 22). Sens likewise showed theoretically how leaflet asymmetry can relax through lipid redistribution and bending (23). More recent theoretical studies by Patil and colleagues and by Chatziantoniou and Berthoumieux explicitly coupled proton fields to deformations of crista-like tubules and vesicles (24, 25). These studies provide a physical basis for considering how coupling between local proton conditions and membrane dynamics may contribute to optical fluctuations of intact mitochondria.

Previous phase-contrast microscopy studies detected energy-dependent changes in the optical parameters and dynamics of individual mitochondria under different osmotic conditions (26, 27). Cantilever-based sensing and optical microscopy have also detected mitochondrial nanomotion (28, 29). Our previous atomic force microscopy (AFM) measurements revealed that nanoscale height fluctuations in isolated mitochondria correlate with membrane potential (30). Although AFM resolved local height fluctuations with high sensitivity, organelles were probed only at a single point, and simultaneous spatial mapping of rapid dynamics across multiple organelles was impractical. Altogether, these findings motivate a quantitative description of how spatially heterogeneous fluctuations combine across a mitochondrial image and how the collective signal responds to bioenergetic perturbations.

Interference reflection microscopy (IRM) is well suited to this purpose. Interference between light reflected from the coverslip and the organelle produces contrast that depends on organelle geometry and optical properties (31, 32). IRM has recently been applied to quality control of isolated mitochondria (33). Our implementation of IRM and associated analysis allows fluctuation amplitude and spatial correlation to be resolved at the level of individual organelles within a parallel acquisition. These optical measurements characterize spatially heterogeneous dynamics through intensity-based measures of amplitude and correlation.

Mitochondrial function is sensitive to matrix volume and the osmotic conditions of the surrounding medium (34), while membrane lipid composition influences cristae architecture (35). Here, we quantify how spatially heterogeneous fluctuations combine into the collective optical signal of individual mitochondria and how this signal responds to bioenergetic perturbations across different media. We use IRM to compare four media with differing osmolarities under three experimental conditions: without added respiratory substrate, with succinate and rotenone, and following protonophore-induced uncoupling. We compare the optical metrics with independent membrane-potential measurements and use BCECF fluorescence lifetimes as a complementary probe of the proton environment. We show that optical fluctuations report mitochondrial energetic state in a medium-dependent manner. We discuss possible nanomechanical contributions from proton transport, membrane mechanics, and osmotic water balance.

## Results

### Reflected Light Interference Reveals Fluctuations in Individual Mitochondria

We recorded fluctuations in the light reflected from individual isolated mitochondria. To provide a structural reference, we examined a similar preparation using cryo-electron tomography. The tomographic section shows the mitochondrial envelope and internal membrane profiles (Fig. 1A). The tomographic view provides structural context for the optical fluctuation measurements.

**Figure 1.**
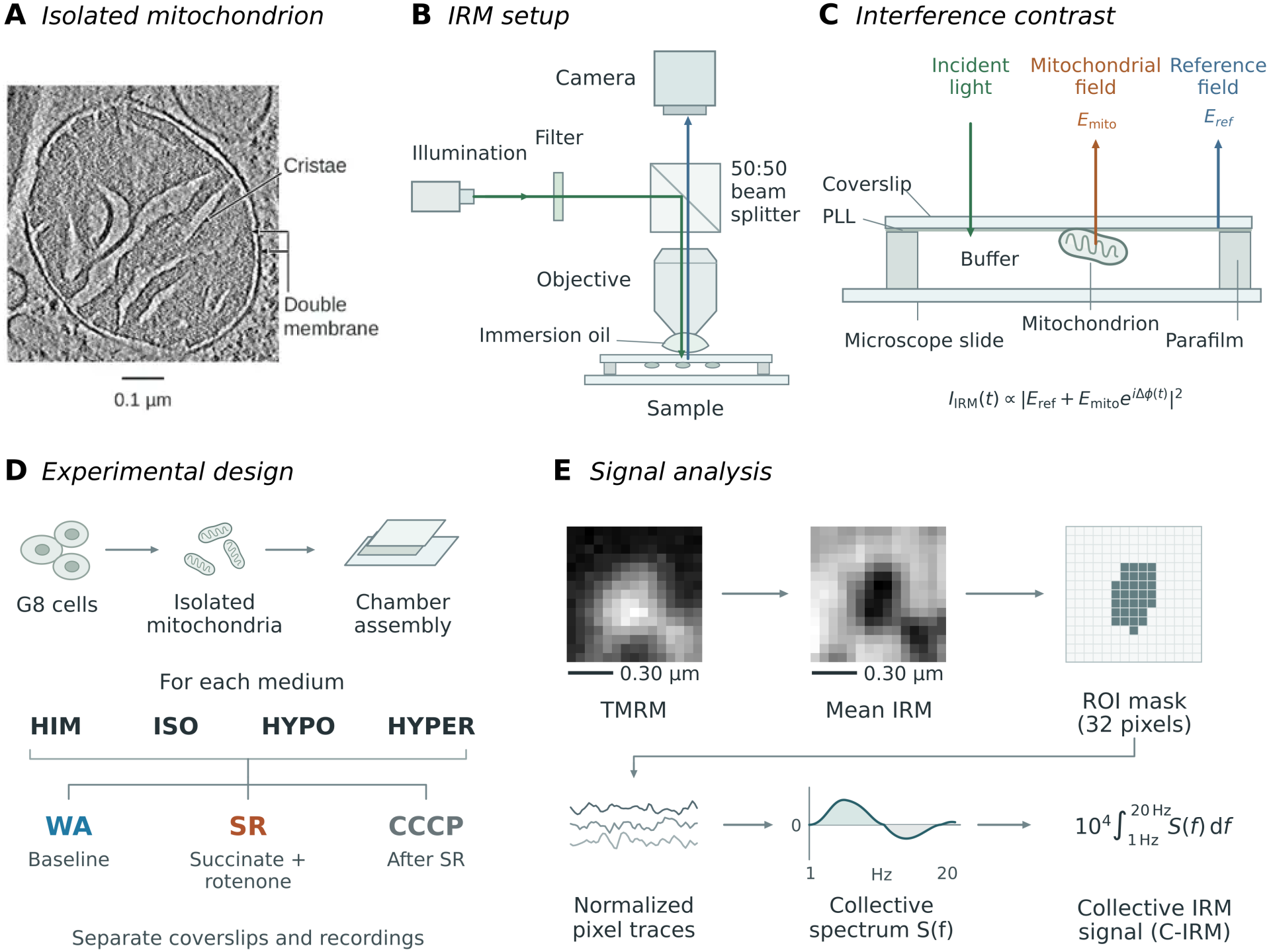
Imaging and analysis of optical fluctuations in isolated mitochondria. (A) Cryo-electron tomographic section of an isolated mitochondrion from G8 mouse skeletal-muscle myoblasts in HIM buffer. The labels indicate cristae and the double membrane. Scale bar, 0.1 μm. (B) Simplified epi-reflection setup with a 50:50 beam splitter, sharing the objective for illumination and collection. Light path through the objective, immersion oil, and coverslip is shown. Green and blue arrows indicate incident and returned light, respectively. (C) Parafilm strips support the coverslip above the microscope slide (sealed with molten wax). Mitochondria adhere via poly-L-lysine (PLL) to the coverslip underside. The incident light is shown in green. The reflected reference field from the coverslip–buffer interface (blue) and the mitochondrial field (orange) interfere at the detector. The schematic represents a slowly varying relative optical phase, Δφ(t), associated with changes in organelle position and optical path length. (D) Isolated mitochondria were imaged in mannitol–sucrose medium (HIM) or sucrose-based isotonic (ISO), hypotonic (HYPO), or hypertonic (HYPER) media. WA: baseline (without additions). SR: succinate (complex II substrate) and rotenone (complex I inhibitor). CCCP (carbonyl cyanide m-chlorophenyl hydrazone): uncoupler added after SR. (E) TMRM fluorescence reference image, temporal mean IRM image, and manually reviewed 32-pixel illustrative region of interest (ROI) mask for HIM SR R03:160, each shown in a 15 × 15 recorded-pixel window. The 0.3 μm scale bars span five recorded pixels. The mask boundary was selected manually using overlaid TMRM and IRM images. This illustrative mask is distinct from the 70-pixel mask used for the same object in the population analysis. The fluorescence reference supplies the fixed spatial weights; IRM supplies the temporal traces (Methods and Fig. S2). The lower row illustrates the calculation schematically. Normalized pixel traces were obtained by subtracting a fitted straight line from each pixel’s IRM intensity trace and dividing the remaining variations by that pixel’s original mean intensity over the analyzed interval. Collective spectrum S(f) contains cross-contributions between ROI pixels after the individual-pixel spectral terms are subtracted from the spectrum of the fluorescence-weighted mean trace. The collective IRM signal, C-IRM, is the signed 1–20-Hz integral of S(f), with the factor 10⁴ converting fractional-intensity squared to %². Panels A and E show different organelles in HIM.

Mitochondria were attached to a glass coverslip inside a liquid chamber and imaged in reflection mode (Fig. 1B, C). Fluorescent markers were used to identify and localize the organelles. Light reflected from the glass–solution interface interfered with light returned by the organelle, producing a signal sensitive to its geometry and optical contrast. The time-dependent signals were extracted from reflected-light movies. Each mitochondrial image allowed us to follow fluctuations locally at optically resolved positions. This allowed us to ask both how strongly the intensity fluctuated and whether different regions changed together.

We compared isolated mitochondria at baseline, after addition of respiratory substrate, and after uncoupling in four media (Fig. 1D). These comprised a standard mannitol–sucrose isolation medium (HIM) and three sucrose-based media of different osmolarities, designated isotonic (ISO), hypotonic (HYPO), and hypertonic (HYPER). Within each experiment and medium, aliquots from the same mitochondrial isolation were assigned to the three conditions and imaged on separate coverslips. This design allowed us to compare the optical dynamics of individual mitochondria across respiratory conditions while testing how the surrounding medium modifies the response.

### How Local Fluctuations Combine Across a Mitochondrial Image

The changing image of a mitochondrion contains signals from many different positions. We used fluorescence of tetramethylrhodamine methyl ester (TMRM) to identify organelles and generate candidate regions of interest (ROIs), whose boundaries were reviewed and, where needed, adjusted manually using overlaid TMRM and IRM images. The IRM movies provided the fluctuation signals (Fig. 1E). Because TMRM emission depends on membrane potential, a blue fluorescent protein targeted to mitochondria provided the spatial reference for uncoupled preparations. The fluorescence reference image also supplied fixed spatial weights for averaging the normalized IRM traces: brighter reference pixels received larger weights. Each pixel’s weight remained unchanged throughout the recording, and the weights within each ROI summed to one (Methods and Fig. S2). Control recordings acquired without TMRM and analyzed using binary masks with equal pixel weights reproduced the same ordering of mean collective fluctuations across conditions within each medium (Fig. S5).

Power spectra were computed from the normalized intensity fluctuations at pixel resolution. To quantify how fluctuations from distinct pixels combine, we calculated the spectrum of their fluorescence-weighted mean and subtracted the individual-pixel spectral contributions. The resulting collective spectrum, S(f), contains signed cross-pixel terms that describe reinforcement or cancellation between local signals (Supporting Information, “Static fluorescence weights and collective spectrum”). We define the collective IRM signal, C-IRM, as the integral of S(f) over 1–20 Hz. With the fractional-intensity normalization used in the Supporting Information, multiplication by 10⁴ gives C-IRM in squared-percent units (%²); equivalently, C-IRM is the direct integral of the spectra plotted in %²/Hz. C-IRM therefore measures the net cross-pixel fluctuation contribution within the analyzed frequency band.

C-IRM depends jointly on local fluctuation amplitudes and the relationships between them. We therefore complemented this measure with normalized correlations, which describe how closely signals from different positions on a single mitochondrion vary together after amplitude normalization. Figure 1E summarizes the analysis, while Figs. S2 and S3 provide the calculations and demonstrate agreement between spectral and spatial representations. C-IRM summarizes the net contribution of local fluctuations to the collective signal, whereas normalized correlations describe their spatial similarity. Using both measures distinguishes changes in overall fluctuation strength from changes in how local signals vary together.

### Bioenergetic State and Incubation Medium Shape Mitochondrial Fluctuations

A striking dependence on the mitochondrial environment emerged when we examined how collective optical fluctuations responded to the same bioenergetic perturbation across different incubation media. In HIM, illustrative IRM, mito-BFP, and TMRM images show individual mitochondria under baseline (without additions: WA), succinate-supported (succinate+rotenone: SR), and uncoupled (CCCP) conditions (Fig. 2A). The mean collective IRM spectrum showed an enhanced response under succinate-supported conditions, with substantially lower signals at baseline and following uncoupling (Fig. 2B).

**Figure 2.**
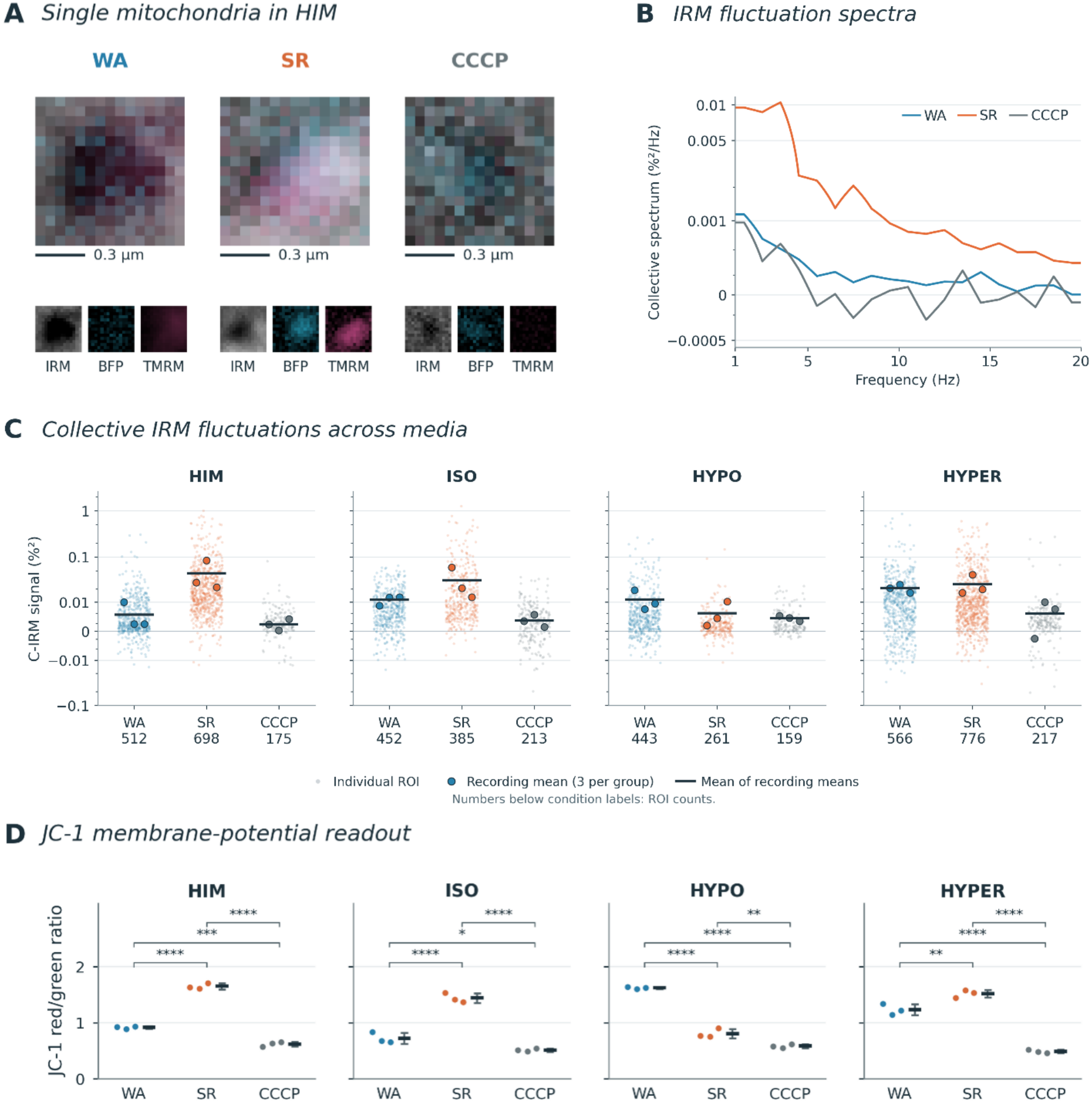
Collective IRM and JC-1 responses depend on the incubation medium. HIM is the standard mannitol–sucrose isolation medium. ISO, HYPO, and HYPER are isotonic, hypotonic, and hypertonic sucrose media. Colors denote baseline (WA, blue), succinate plus rotenone (SR, orange), and uncoupling with CCCP after SR (gray). (A) Images in HIM show IRM, mitochondria matrix-targeted blue fluorescent protein (mito-BFP; BFP in the panel), and tetramethylrhodamine methyl ester (TMRM). Large images show channel overlays; the smaller images show the separate IRM, BFP, and TMRM channels in grayscale, cyan, and magenta, respectively. Each illustrative crop spans 15 × 15 recorded pixels. Scale bars, 0.3 μm. The images come from a separate set of illustrative acquisitions. (B) Signed collective IRM spectra in HIM, averaged within recordings and then equally across three recordings per condition. The collective spectrum contains the cross terms between distinct ROI pixels. Spectral density is expressed in %²/Hz. Displayed 1-Hz frequency averages preserve the signed 1–20-Hz integral; all calculations use the original frequency resolution. (C) Collective IRM signal (C-IRM), defined as the signed 1–20-Hz integral of the collective spectrum, for 4,857 regions of interest (ROIs) from 36 recordings across the full dataset, with three recordings per medium–condition combination. Values are expressed in squared percent units of relative IRM intensity (%²). Small dots represent individual ROIs, and larger outlined circles show the three-recording means in each group. The number below each condition label is the analyzed ROI count. Horizontal bars show the equally weighted mean of the three-recording means. ROI counts are also given in Table S1. (D) JC-1 is a membrane-potential-sensitive fluorescent probe; its red/green ratio is red aggregate fluorescence divided by green monomer fluorescence and is dimensionless (36). Measurements used three independent mitochondrial isolations per condition, with different isolations for WA, SR, and CCCP. Each dot represents an isolation-level value; bars show mean ± SD, where SD is standard deviation. Statistical annotations in D use one-way analysis of variance (ANOVA) with Tukey comparisons within each medium, based on isolation-level observations. From bottom to top in D, comparison lines denote WA–SR, WA–CCCP, and SR–CCCP. P denotes the adjusted statistical P value: ns, not significant, P > 0.05; *, P ≤ 0.05; **, P ≤ 0.01; ***, P ≤ 0.001; ****, P ≤ 0.0001. The inverse-hyperbolic-sine (asinh) vertical scales in B and C are approximately linear near zero and compress larger magnitudes while displaying both positive and negative values. For B and C, all preparations contained TMRM. TMRM fluorescence provided masks and fixed spatial weights for WA and SR, and mito-BFP provided them for CCCP.

Osmotic stress revealed an unexpected reversal in the group means (Fig. 2C). Extending the analysis to 4,857 mitochondrial ROIs across 36 recordings, mean C-IRM was higher under succinate-supported conditions than at baseline in HIM, ISO, and HYPER. In the hypotonic medium (HYPO), however, the response was inverted: succinate-supported preparations exhibited a lower mean C-IRM than their baseline counterparts. The direction of the mean optical response therefore differed between incubation environments. This pattern demonstrates that the relationship between metabolic conditions and mitochondrial optical fluctuations depends on the organelle’s surroundings. Group means give equal weight to three recordings per medium and condition. Descriptive summaries are provided in Table S2.

We also identified mitochondria directly in reflected-light images and analyzed the IRM traces using binary masks with equal pixel weights. These recordings were acquired without TMRM. This analysis reproduced the medium-dependent response observed in the fluorescence-guided dataset: mean collective fluctuations were higher under SR than under WA in HIM, ISO, and HYPER, but lower in HYPO. Following uncoupling, mean collective fluctuations were lowest in all four media (Fig. S5). Thus, C-IRM reports a respiratory response whose direction depends on the incubation medium, and the same medium-dependent ordering is recovered from reflected-light masks without fluorescence-based pixel weighting.

### Mitochondrial Fluctuations Echo Changes in Membrane Potential

Mitochondria maintain a potential across their inner membrane. We used a fluorescent indicator of this membrane potential to ask whether the optical fluctuations were accompanied by changes in this electrical state (Fig. 2D). We compared the direction of the optical response with independent measurements of relative membrane potential.

We used a fluorescent dye, JC-1, whose red/green emission ratio is sensitive to membrane potential. Relative to baseline, the red/green ratio and mean C-IRM were both higher with respiratory fuel in HIM, ISO, and HYPER. In HYPO, the hypotonic medium, both were lower (Fig. 2C, D).

After CCCP treatment, the mean JC-1 red/green ratio was lower than at baseline or under SR in every medium. Mean C-IRM was lower than at baseline or under SR in all four media (Table S2). These measurements came from separate mitochondrial populations examined using different measurement principles. Together, the matching direction of the SR-versus-WA response and the lower values after uncoupling link C-IRM to the energetic response reported independently by JC-1. Their shared reversal in HYPO emphasizes that this relationship must be interpreted within the corresponding medium.

### Collective Fluctuations and Normalized Pixel Relationships

To distinguish local fluctuation amplitude from spatial relationships, we mapped three features of each mitochondrial image (Fig. 3A, B). The local-power map, P, and the collective-contribution map, Q, display the pixel quantities Pᵢ and Qᵢ defined in the Supporting Information (“Pixel maps and normalized pair relationships”). P shows the 1–20-Hz power of relative intensity fluctuations at each position, including measurement noise. Q shows the signed, fixed-weight contribution of that position to the cross-pixel signal: positive and negative values reinforce or offset the net response, respectively, and the ROI mean of Q equals C-IRM. The normalized correlation map, ρ, describes how closely each pixel’s fluctuations resemble those of the remaining pixels after amplitude normalization, with equal weight given to pixel pairs. These maps distinguish local fluctuation strength from its contribution to the combined signal and from normalized spatial similarity.

**Figure 3.**
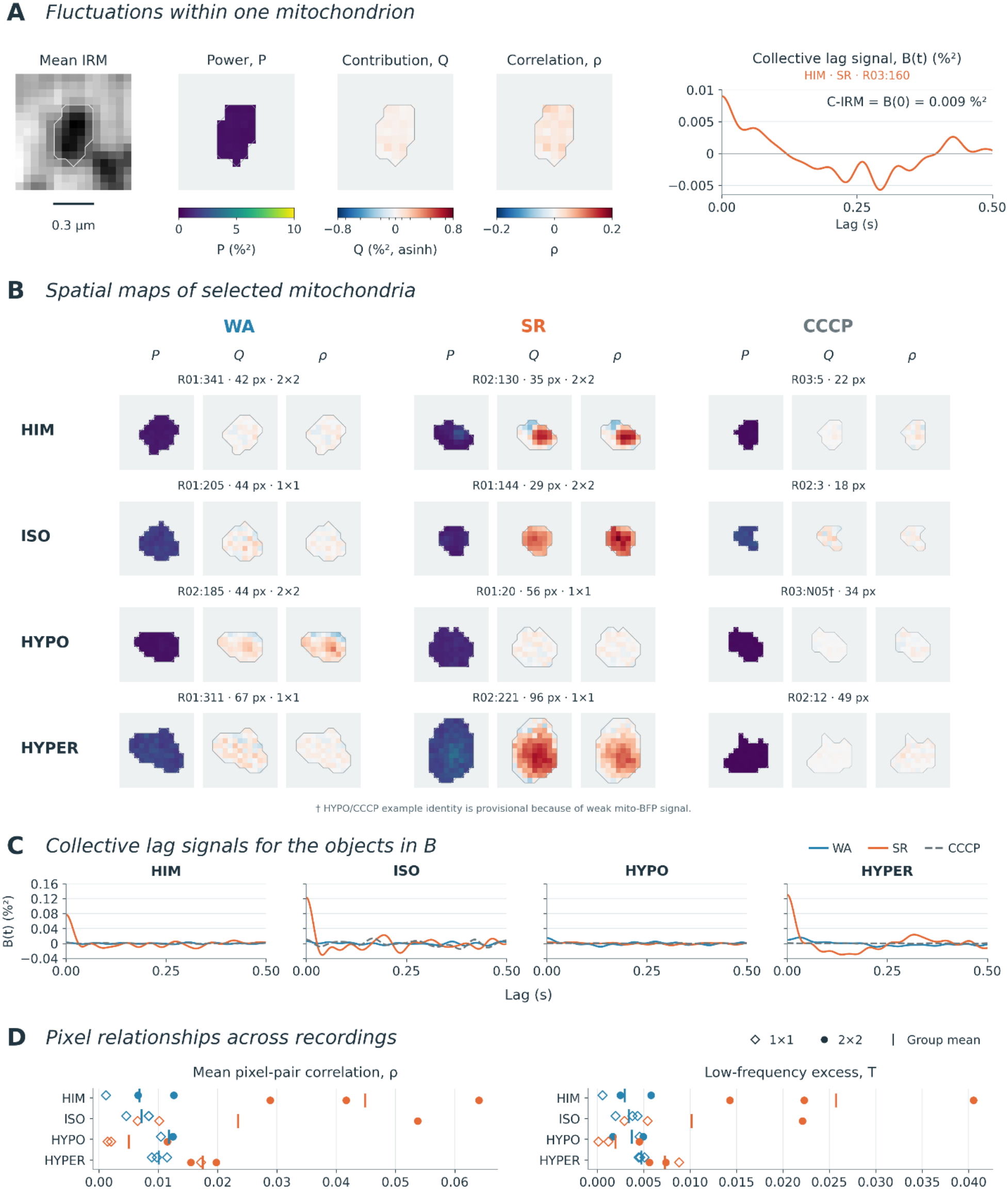
Spatial contributions to the collective IRM signal and normalized pixel relationships. (A) The same mitochondrion as in Figure 1E, recorded in HIM under SR conditions (recording R03, ROI 160; 32 pixels in the illustrative mask). The mean IRM image shows the recording-averaged intensity; the outline identifies the region of interest (ROI). Local power, P, is the 1–20-Hz power of relative intensity fluctuations at each pixel, including measurement noise. Collective contribution, Q, is the signed, fluorescence-weighted cross-pixel contribution after removing self-terms, scaled so that its mean across the ROI equals C-IRM = B(0). P and Q are maps of Pᵢ and Qᵢ defined in the Supplementary Methods. The correlation map, ρ, gives each pixel’s mean normalized correlation with the other pixels over 1–20 Hz. Each pixel is normalized to unit band power, and pixel pairs receive equal weight. Warm and cool colors in Q and ρ indicate positive and negative values; white marks zero. P, Q and B(t) are expressed in squared-percent units (%^2^) of relative IRM intensity; ρ is dimensionless. All four image windows in A show the same 15 × 15 recorded pixels at the same display scale. Scale bar, 0.3 μm. (B) Corresponding maps for twelve illustrative ROIs, arranged by medium and condition. Examples were selected for readable spatial patterns and contrasting collective signals; CCCP selection also prioritizes fluorescence-marker support. A and B share the same color limits; Q uses an inverse hyperbolic sine scale. Each window spans 15 × 15 recorded pixels. Labels give the recording, ROI identifier and number of pixels in the displayed mask; camera binning is given where recorded. Eleven examples use masks from the population analysis. The HYPO/CCCP example, labelled N05†, uses its separately saved 34-pixel illustrative mask; its mitochondrial identity is provisional because its mito-BFP signal was weak. Fixed spatial weights use TMRM for WA/SR and mito-BFP for CCCP. The spatial scale bar applies only to A. (C) Collective lag curves, B(t), for the same objects in B, calculated as the cosine transform of the signed 1 –20-Hz collective spectrum and plotted on common axes. Their shape reflects the selected 1–20-Hz frequency band, and B(0) equals C-IRM. WA, blue; SR, orange; CCCP, gray dashed. (D) Recording-level summaries for WA (blue) and SR (orange), comprising 4,093 ROIs in 24 recordings. Here ρ is the ROI mean normalized correlation across distinct pixel pairs. Low-frequency excess, T, is the 1–5-Hz integral of the normalized mean pair co-spectrum minus 4/15 of its 5–20-Hz integral. Positive T indicates greater mean co-spectral density at 1–5 Hz; both metrics are dimensionless. Open diamonds and filled circles indicate recording means with 1 × 1 and 2 × 2 camera sampling, respectively. Vertical bars show the equally weighted means of three recordings per medium and condition. HIM, standard mannitol– sucrose isolation medium; ISO, isotonic; HYPO, hypotonic; HYPER, hypertonic. WA, baseline without added respiratory substrate or inhibitor; SR, succinate-supported conditions with complex I inhibited by rotenone; CCCP, uncoupling with carbonyl cyanide m-chlorophenyl hydrazone after SR pretreatment. TMRM, tetramethylrhodamine methyl ester; mito-BFP, mitochondria-targeted blue fluorescent protein.

The collective contribution (Q) varied across pixels within the same mitochondrial ROI. Some local changes reinforced the combined optical signal, while others partly offset it (Fig. 3A, B). Regions with strong fluctuations therefore did not necessarily make a strong positive contribution to the collective signal. The response depended on both the amplitude of local intensity fluctuations and how they combined with intensity fluctuations in the remaining pixels within the ROI. The lag curves show the temporal structure of the collective contribution for each example; their zero-lag value, B(0), equals C-IRM (Fig. 3C; Supporting Information, “Band integration and lag representation”).

Figure 3D summarizes normalized pixel-pair correlations and low-frequency excess at the recording level. Both metrics were higher under SR than under WA in HIM, ISO, and HYPER, and lower in HYPO, matching the direction of the mean C-IRM response (Figs. 2C and 3D). The normalized metrics show that the response includes changes in spatial relationships, beyond the amplitude information retained in C-IRM. Figure 3 therefore explains how a collective signal emerges from heterogeneous local fluctuations: P identifies where fluctuations are strong, Q identifies which regions reinforce or offset the net signal, and ρ describes their similarity after amplitude normalization. C-IRM provides the compact comparison across conditions, while these spatial measures explain how local amplitudes and relationships contribute to it.

### A Proton-Sensitive Probe Reveals the Same Energetic Pattern

The proton-motive force includes both the electrical potential and the pH difference across the inner mitochondrial membrane. Having compared IRM with the membrane-potential-sensitive JC-1 ratio, we next examined the proton-sensitive component of the mitochondrial response. Protonation can affect membrane organization (20–22), providing a possible link between the proton environment and optical fluctuations. We used BCECF (37) and fluorescence lifetime imaging (FLIM) in HIM to obtain a complementary readout based on fluorescence decay rather than dye intensity (Fig. 4A). This measurement asks whether the conditions associated with different C-IRM signals also alter the environment sensed by a pH-sensitive probe.

**Figure 4.**
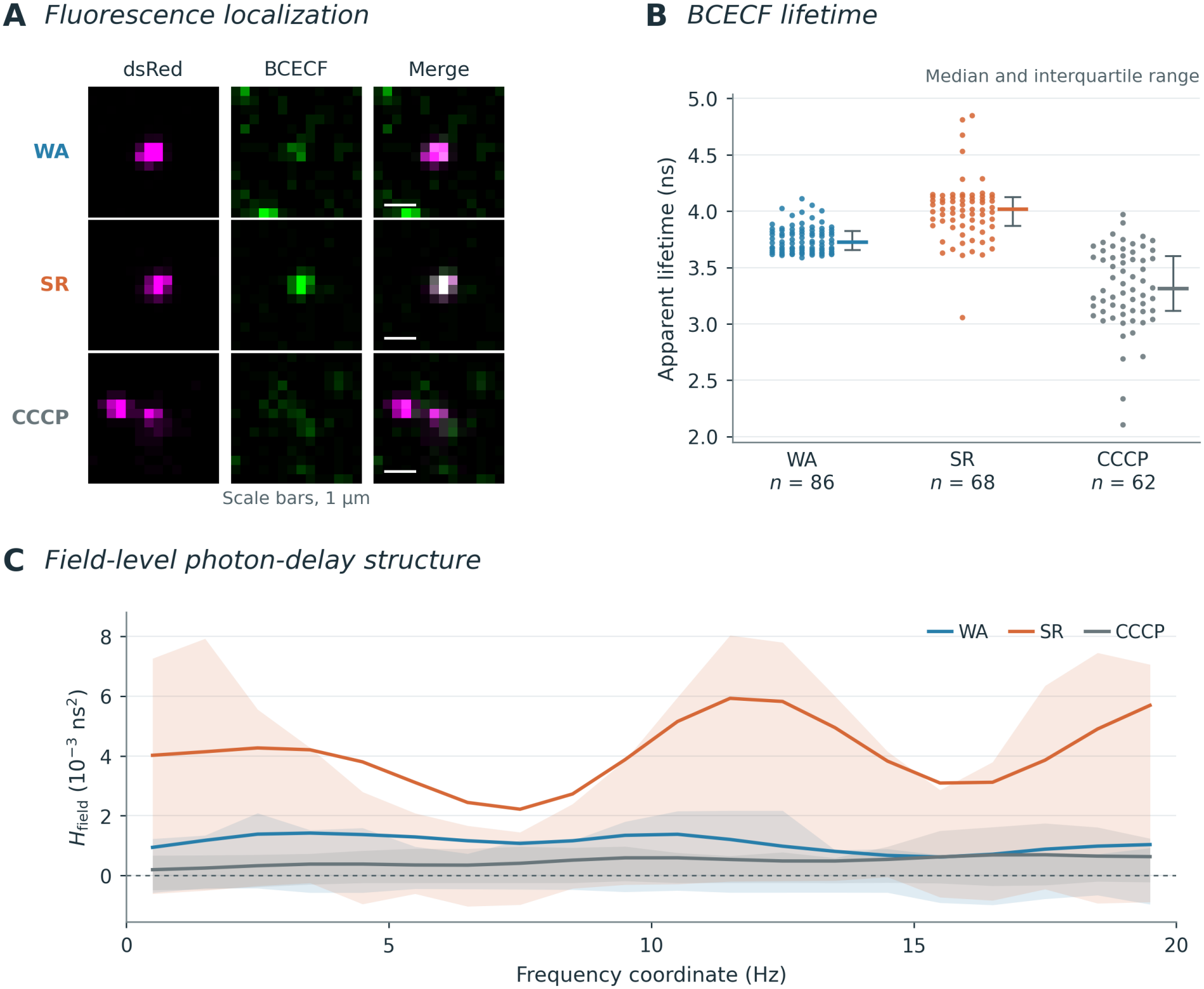
Apparent BCECF lifetimes and scan-encoded photon-delay structure in HIM. BCECF is 2′,7′-bis-(2-carboxyethyl)-5-(and-6)-carboxyfluorescein, a pH-sensitive fluorescent probe; HIM is the standard mannitol–sucrose isolation medium. Colors denote baseline (WA, blue), succinate plus rotenone (SR, orange), and uncoupling with CCCP after SR (gray). **(A)** Representative images of dsRed, a red fluorescent protein, displayed in magenta; BCECF, displayed in green; and their overlay (Merge). Channels are independently contrast-scaled to emphasize spatial correspondence; quantitative comparisons use the fitted fluorescence lifetimes. Each crop spans 14 × 14 recorded pixels. Scale bars, 1 μm. **(B)** Apparent monoexponential tail lifetimes for all 216 regions of interest (ROIs) from three independent experiments: 86 WA, 68 SR, and 62 CCCP. Dots show individual ROIs. Colored horizontal bars mark pooled medians, and gray vertical bars show interquartile ranges. The respective medians are 3.73, 4.02, and 3.31 ns (nanoseconds). Fits use a single exponential plus a constant background over 8.5–18.5 ns after the field-wide fluorescence peak. Within-experiment lifetime medians and counts are reported in Table S4. **(C)** Field-level scan-encoded photon-delay structure from the same records. *H*_field_ denotes the corrected squared Fourier-amplitude descriptor after pooling and centering photon delays from the union of retained ROI pixels within each field. Pixels outside this union were not included. Curves show equally weighted field means (29 WA, 20 SR, and 19 CCCP); shading shows the field interquartile range at twenty frequency coordinates, 0.5, 1.5, …, 19.5 Hz. The expected squared amplitude under permutation of observed photon delays over fixed acquisition times is subtracted; the dashed line marks this zero reference. *H*_field_ is expressed in ns^2^, with axis labels in units of 10^−3^ ns^2^. Raster scanning couples spatial position to acquisition time, so these coordinates describe scan-encoded photon-delay structure. Figure S4C shows the corresponding ROI-level summaries. FLIM used a separate mitochondrial cohort. Figure S4A–B shows decay fits and residuals. Tables S5 and S6 report sensitivity analyses.

In each of the three independent experiments, median apparent BCECF lifetimes were longest in preparations supplied with respiratory fuel, intermediate at baseline, and shortest in preparations with a dissipated proton gradient (Fig. 4B and Table S4). Pooled across experiments, the corresponding medians were 4.02, 3.73, and 3.31 ns. The calibration was performed in solution and provides a reference for qualitative pH interpretation; mitochondrial measurements are reported as apparent lifetimes, without assigning absolute matrix pH (Supplementary Methods).

We next examined how the pH-sensitive BCECF signal varied over the course of each scan. As the microscope sampled successive positions within mitochondrial regions, we related each photon’s delay after excitation to its acquisition time. In all three experiments, this measure of within-scan variation was highest, on average across fields, during succinate-supported respiration (Fig. 4C).

In HIM, the lifetime ordering is consistent with a more alkaline mitochondrial environment under SR and a more acidic environment after CCCP, relative to WA. These results complement the membrane-potential measurements by showing that the energetic response retained after isolation also has a proton-sensitive signature. The strongest C-IRM response in HIM thus accompanies changes in both potential-sensitive and proton-sensitive readouts. BCECF-FLIM adds information about the proton environment and its possible contribution to the optical response; the solution calibration supports this qualitative interpretation without assigning an absolute matrix pH.

## Discussion

Collective optical fluctuations vary with bioenergetic condition and incubation medium. Our previous AFM measurements directly resolved fluctuations in the height of the outer mitochondrial membrane (30). In our optical model, we assume that reflection at the interface between this membrane and the surrounding buffer dominates the mitochondrial contribution to the IRM signal (Fig. 1C). The SR-versus-baseline changes in the mean collective optical signal and the JC-1 red/green ratio, an independently measured indicator of membrane potential, indicated the same direction in all four media. Mean C-IRM was lower after CCCP than at baseline or under SR in every medium. In the control dataset using masks defined from reflected light alone, CCCP means were lower than both baseline and SR in every medium (Fig. S5). These observations connect the optical response to mitochondrial energetic conditions. How might the work of respiratory proteins in the inner membrane give rise to optical fluctuations at the mitochondrial surface?

The crista membrane across which mitochondria store energy is also a structure that can bend and reorganize. Its folds change with metabolic conditions (2), and their organization influences the arrangement and function of the respiratory machinery (3, 6). The volume enclosed by the inner membrane can affect the use of respiratory fuel (34), while lipid composition, osmotic pressure, and membrane elasticity influence mitochondrial shape (35, 38). Changes in volume and membrane organization therefore offer a possible link between energetic conditions and optical fluctuations. One possible source of motion is the force that a respiratory pump exerts on the inner membrane during its transport cycle. Active-membrane theories developed by Prost and Bruinsma, Ramaswamy and colleagues, and Lacoste and Lau predict that such forces can amplify thermal fluctuations in membranes (13–15). In reconstituted vesicles, activating transmembrane pumps indeed increased the amplitude of membrane fluctuations (16–18).

Protons may link the work of mitochondrial pumps to changes in the surrounding membrane. In vesicles containing cardiolipin, local acidification induced reversible folds resembling cristae (20). Local protonation can change the electrostatic repulsion between neighboring lipid headgroups, altering packing in one leaflet and favoring bending (20–22). Within mitochondria, transient changes in acidity accompany changes in membrane potential (39). Proton pumping is linked to the machinery that uses the potential to make ATP (40), and local proton gradients may vary across the inner membrane (11, 41, 42). Crista junctions help maintain electrochemical compartmentalization, allowing individual cristae to sustain distinct membrane potentials and a degree of functional autonomy (12). We therefore propose a feedback mechanism in which proton-dependent changes in membrane chemistry affect how the membrane bends and resists deformation, while membrane organization influences the local conditions for proton transfer. Calculations for crista-like geometries predict that a proton gradient along the membrane can change its preferred curvature (24, 25). Such deformations could be transmitted to the outer membrane through membrane contact sites (7) or fluid flows in the intermembrane space. The resulting surface motion could contribute to the height fluctuations measured by AFM (30) and, by changing the membrane position relative to the coverslip, modulate the IRM signal.

The BCECF measurements show how the proton environment varies across the respiratory conditions in HIM. Succinate-supported mitochondria had the longest BCECF lifetimes, consistent with a more alkaline environment (37), and showed the greatest variation in photon delays across the scan (Fig. 4B, C). In separate preparations, this same condition produced the highest JC-1 red/green ratio and the strongest C-IRM response (Fig. 2C, D).

The response to succinate depended on the medium osmolarity. The mean JC-1 red/green ratio and C-IRM were higher under SR than at baseline in HIM, ISO, and HYPER. Both were lower under SR in HYPO (Fig. 2C, D). In this interpretation, differences in ion and water balance could alter the volume enclosed by the inner membrane and the tension of its cristae membranes. Diffusion of metabolites and of the counterions that screen membrane charge could redistribute solutes locally. If this changes the osmotic balance across the inner membrane, water movement could alter matrix volume and the mechanical load on the mitochondrial envelope. Neighboring cristae can also sustain different membrane potentials. In cells lacking both OPA1 and DRP1, detached crista vesicles formed closed compartments within the matrix and had a higher membrane potential than the inner boundary membrane (12). If crista junctions restrict exchange, local changes in ionic conditions and membrane tension could differ from one crista to the next.

The spatial maps reveal heterogeneous optical dynamics within individual mitochondria. By separating fluctuation amplitude from normalized spatial correlation, our analysis distinguishes the strength of local fluctuations from the similarity of their temporal dynamics across the mitochondrial image. A region can have appreciable local power yet contribute little to C-IRM if its fluctuations are weakly related to, or oppose, fluctuations elsewhere. In the HIM SR R02:130 example, one region reinforced the collective signal while another partly offset it (Fig. 3B). The coexistence of reinforcing and opposing contributions makes the spatial pattern itself an informative feature of the mitochondrial response. Local differences in the polarization or tension of cristae could contribute to these distinct regional dynamics.

The next step is to determine which physical changes give rise to the observed optical fluctuations. The reflected-light signal depends on both geometry and optical contrast (31, 32), so it does not directly measure membrane displacement. Simultaneous AFM and IRM measurements at the same site might test how closely surface height tracks reflected intensity. Varying sucrose concentration at fixed ionic composition while measuring mitochondrial volume and membrane potential would test whether the reversal in HYPO accompanies swelling. At matched osmolarity and bulk pH, changing buffer capacity while recording local pH and IRM in the same organelle would test whether attenuating local pH changes also attenuates optical fluctuations. Pairing IRM with crista-resolved potential imaging could then reveal whether a local depolarization precedes an optical change in the corresponding region.

The theory of active membranes provides a physical basis for understanding how energy-consuming membrane proteins can generate nonequilibrium fluctuations (13–15). Theoretical studies of mitochondrial cristae further suggest that local proton gradients can induce membrane deformation by modifying membrane curvature and lipid organization (24, 25). These mechanisms provide possible links between respiratory activity in the inner membrane and fluctuations at the mitochondrial surface.

## Conclusions

Together, these measurements identify C-IRM as a compact optical readout of mitochondrial responses to bioenergetic perturbations. P and Q maps locate local fluctuation power and signed collective contributions; normalized correlation ρ describes spatial similarity, and low-frequency excess T describes the spectral balance of those relationships. The ordering of C-IRM across conditions was preserved in recordings acquired without TMRM and analyzed using IRM-defined masks with equal pixel weights, supporting measurements that do not require fluorescence-derived regions or weights.

Interpretation requires control of the measurement environment. Medium composition, osmolarity, and associated changes in mitochondrial volume, membrane mechanics, and optical contrast can alter the response (31, 32, 34, 35, 38). The reversal in HYPO shows why a larger C-IRM value cannot be assigned a universal energetic meaning across media. Functional comparisons therefore require matched media and acquisition conditions, with osmotic and optical changes controlled or independently characterized when conditions differ. Under these conditions, IRM provides a dye-free readout of mitochondrial responses through intrinsic optical dynamics; quantitative estimates of membrane potential, proton gradient, or ATP production would require additional calibration.

## Materials and methods

### Cell culture and mitochondrial isolation

Mitochondria were isolated from G8 myoblasts derived from fetal mouse skeletal muscle (ATCC CRL-1456; RRID:CVCL_3822). Cells were cultured at 37°C and 5% CO₂ in high-glucose DMEM containing 10% fetal bovine serum, 2 mM L-glutamine or GlutaMAX, sodium pyruvate, and 1% penicillin–streptomycin (30).

Isolation followed differential centrifugation (30), with samples kept on ice and centrifugation performed at 4°C. Cells collected in phosphate-buffered saline were pelleted at 450 × g for 3 min, resuspended in 200 μl HIM, and disrupted by 15 passages through a 25-gauge needle. Debris was removed at 1,000 × g for 10 min, and mitochondria were pelleted at 10,000 × g for 15 min. The mitochondrial fraction was washed in HIM using the same clarification and pelleting sequence, then resuspended in 50 μl of the assigned medium. Approximately 2–3 μl was introduced into each IRM chamber.

### Incubation media and bioenergetic treatments

HIM contained 200 mM mannitol, 70 mM sucrose, 10 mM HEPES, 1 mM EGTA, and 1 mM MgCl₂, pH 7.5. HYPO, ISO, and HYPER contained 130, 270, and 370 mM sucrose, respectively, together with 10 mM HEPES, 1 mM EGTA, and 1 mM MgCl₂; pH was adjusted to 7.5 with Tris base. Their measured osmolarities were approximately 150, 290, and 390 mOsm, respectively. No KCl or NaCl was intentionally added. Pellets isolated in HIM were resuspended directly in their assigned media, which were maintained throughout treatment and imaging.

Preparations without added respiratory substrate or inhibitor were designated WA. Succinate-supported preparations (SR) received 10 mM succinate and 1.5 μM rotenone. Uncoupled preparations received 1 μM CCCP after succinate and rotenone. Rotenone and CCCP stocks were prepared in dimethyl sulfoxide (DMSO). IRM and FLIM measurements began approximately 2 min after addition of succinate and rotenone or subsequent CCCP addition, at room temperature.

### Interference reflection microscopy

Mitochondria were attached to coverslips coated with 0.01% (wt/vol) poly-L-lysine in a two-glass liquid chamber (Fig. 1C). Main IRM preparations came from G8 cells stably expressing mito-BFP and contained 0.5 μM TMRM, added after resuspension and incubated for approximately 10 min protected from light. Fluorescence-guided candidate ROIs were reviewed and, where needed, adjusted manually. For TMRM-based ROIs, review and boundary adjustment used overlaid TMRM and IRM images. TMRM reference images supplied fixed spatial weights for WA and SR; mito-BFP supplied this reference for CCCP.

Epi-reflection imaging used an Olympus BX62, a 50:50 beam splitter, a UPlanApo 100×/1.35 NA oil-immersion objective, an Andor Neo sCMOS camera, and 540-nm illumination with a 30-nm bandwidth. Movies contained 400 frames at approximately 60 frames s⁻¹ with 16.636-ms exposures; separate fluorescence reference images used 1-s exposures. Following linear detrending and normalization by each pixel’s original mean intensity, C-IRM was calculated as the signed 1–20-Hz integral of the collective cross-pixel spectrum and expressed in %² (Supplementary Methods). Normalized pixel correlations were evaluated separately. Control recordings acquired without TMRM used IRM-defined masks with equal pixel weights.

### JC-1 measurements of membrane potential

Mitochondria in HIM were loaded with 1 μM JC-1 for 10–15 min on ice, protected from light, and washed at approximately 5,500 × g for 10 min at 4°C (30). Top-read fluorescence was measured in black, flat-bottom 96-well plates using 200 μl per well and six technical wells per condition. Green and red excitation/emission wavelengths were approximately 485/530 nm and 540–545/590–595 nm, respectively. Red/green ratios were calculated after channel-specific blank subtraction and averaged within each mitochondrial isolation.

### BCECF fluorescence lifetime imaging

A separate cohort of mitochondria from G8 cells stably expressing mitochondrial dsRed was maintained in HIM and loaded with approximately 5 μM BCECF-AM, prepared from a DMSO stock, for 20 min on ice protected from light. After 15 min attachment to poly-L-lysine-coated coverslips, samples were gently rinsed three times with HIM, treated, and imaged at room temperature.

A Leica TCS SP8/DMI8-CS with an HC PL APO CS2 63×/1.40 NA oil-immersion objective acquired BCECF fluorescence at 488-nm excitation and 520–550-nm detection; dsRed reference images used 561-nm excitation and 570–620-nm detection. PicoHarp 300 T3 photon records provided one 128 × 128 raster per field. ROIs were outlined using corresponding BCECF and dsRed signals. Photon-delay histograms were fitted over 8.5–18.5 ns after the field-wide fluorescence peak using a monoexponential decay with a nonnegative constant background and a Poisson likelihood. Apparent tail lifetimes were reported in nanoseconds; solution calibration supported qualitative pH interpretation without assigning absolute matrix pH. Scan-encoded photon-delay structure was analyzed separately (Supplementary Methods).

### Cryo-electron tomography

A 3-μl aliquot of mitochondria suspended in HIM buffer was applied to the carbon side of a Lacey Carbon 300-mesh copper grid (Ted Pella, USA), which had been glow discharged for 120 s at 0.5 mbar and 18 W using an Evactron CombiClean system (XEI Scientific, USA). Grids were blotted from both sides for 1.5 s at 4°C and 100% humidity, then plunge frozen into precooled liquid ethane using a Vitrobot Mark IV (Thermo Fisher Scientific, USA).

Following vitrification, grids containing mitochondria labeled with matrix-targeted blue fluorescent protein (mito-BFP) were imaged under cryogenic conditions using a Leica DM6B-Z-FS microscope equipped with an HC PL APO 50×/0.90 NA dry objective and a Hamamatsu C11440-22CU camera. Paired brightfield and widefield fluorescence images were acquired using Matrix Screener in Leica LAS X (v3.7.6.25997), with fluorescence recorded through the Leica DAP filter cube. Images were acquired at 2048 × 2048 pixels with 16-bit depth and a pixel size of 0.13 μm. For the HIM grid, 109 fields were acquired with an exposure time of 110 ms per channel.

Tomographic tilt series were acquired on a Talos Arctica G2 cryo-TEM equipped with a Falcon 4i direct electron detector (Thermo Fisher Scientific, USA) and operated at 200 kV. Previously acquired fluorescence microscopy data were correlated with cryo-TEM images using MAPS v3.31 (Thermo Fisher Scientific, USA) to identify mitochondria-rich regions for tilt-series acquisition. Images were recorded in counting mode at a nominal magnification of ×28,000, corresponding to a physical pixel size of 5.09 Å. A dose-symmetric scheme with 2° increments was used to acquire 61 tilts per tomogram. The nominal defocus range was 4–7 μm, and a 100-μm objective aperture was inserted. EER movies were acquired using Tomography 5 (Thermo Fisher Scientific, USA), with a cumulative dose of approximately 122 e⁻/Å² per tilt series.

Motion correction and contrast transfer function (CTF) estimation were performed using WarpTools (Warp v2.0.0) (43). Fiducial-free tilt-series alignment was performed using AreTomo2 (44). Tomograms were reconstructed using WarpTools at a voxel size of 10 Å with the deconvolution filter enabled. IMOD v5.1.12 was used for visualization (45).

### Experimental design and statistical analysis

The main IRM study included three independent experiments, each covering all four media and three conditions. Within each experiment and medium, aliquots of the same preparation supplied conditions imaged on separate coverslips. The dataset comprised 36 recordings and 4,857 ROIs. Separate FLIM experiments included 216 ROIs in 68 fields from three independent experiments. Sampling is detailed in Table S1 and Figure S5.

IRM and FLIM comparisons were descriptive. IRM summaries weighted recordings equally; lifetime summaries used pooled ROI medians and interquartile ranges, with experiment-specific summaries reported separately. Photon-delay comparisons in Figure 4C weighted fields equally. JC-1 comparisons used one value per independent isolation, with three isolations per condition, and unpaired ordinary one-way ANOVA followed by Tukey-adjusted comparisons within each medium. Extended protocols, image processing, signal calculations, quality control, and statistical procedures are provided in the Supplementary Methods in Supporting Information.

## Acknowledgments

The authors are grateful to Atan Gross, Irit Rosenhek-Goldian, and Sidney R Cohen for conceptual inspiration based on previous work. ME is incumbent of the Sam and Ayala Zacks Professorial Chair in Chemistry. This research is made possible in part by the historical generosity of the Harold Perlman family.

## Author contributions

EOZ developed computational methods and signal-processing workflows for IRM, FLIM, and CLEM data and performed the corresponding quantitative analyses. EOZ collected the IRM data. RN performed the FLIM microscopy experiments together with EOZ. AD made the CLEM recordings. RK and SGW conducted the cryo-electron tomography experiments and performed tomographic reconstruction, processing, and analysis. SS contributed to data validation and verification of analytical results. IAK performed plasmid DNA preparation and cell transfection. SVN provided conceptual guidance on the biological aspects of the experimental design and contributed to the biological interpretation of the results. ME supervised the research and provided scientific guidance throughout the project.

## Data and code availability

The data and analysis code supporting this study will be made publicly available upon publication of the peer-reviewed article. The Supplementary Methods describe the computational workflow used to calculate C-IRM, spatial maps, and normalized pixel relationships.

