## Supplementary material for "Probing Mitochondrial Bioenergetics Through Optical Fluctuations": 2. Supporting Information

Supplementary results, extended methods, Tables S1–S6, and Figures S1–S5.

#### Supplementary results

##### Additional IRM control recordings

The additional IRM control analysis comprised 6,785 ROIs from 36 recordings acquired without TMRM from three independent mitochondrial isolations, with three recordings per medium–condition combination (Fig. S5). Across all four incubation media, the mean collective IRM signal (C-IRM) under CCCP was lower than under both WA and SR.

Relative to WA, mean C-IRM under SR was higher in HIM, ISO, and HYPER and lower in HYPO. The direction of the response agreed with the main fluorescence-guided IRM dataset in all four media. Thus, the medium-dependent response and the lower signal after uncoupling were also observed when ROIs were defined from IRM images and assigned uniform pixel weights.

##### BCECF lifetime consistency and sensitivity analyses

At the selected fitting window of 8.5–18.5 ns, median apparent BCECF lifetimes followed the same ordering (SR > WA > CCCP) in all three independent experiments. The SR–WA differences were 0.298, 0.170, and 0.344 ns, respectively (Table S4). This ordering was also preserved when ROI lifetimes were averaged within fields and all fields were weighted equally.

A retrospective analysis restricted to ROIs meeting the optical-support criteria included 102 mitochondria (31 WA, 41 SR, and 30 CCCP). The pooled median lifetimes were 3.672, 3.960, and 3.314 ns for WA, SR, and CCCP, respectively, reproducing the overall pattern observed in the full dataset. The same ordering was retained in E1 and E2, whereas E3, represented by only five ROIs in this subset, showed WA > SR > CCCP (Table S5).

The sensitivity of the lifetime estimates to the fitting window was assessed by shifting either boundary of the selected interval by 1 ns. The pooled ordering SR > WA > CCCP was preserved across all four alternative windows (Table S6). Shifting the upper boundary also preserved this ordering in each individual experiment, whereas shifting the lower boundary reversed the SR–WA difference in E1 or E2, depending on the direction of the shift. Together, these analyses support the pooled ordering of apparent lifetimes across conditions, while showing that individual-experiment contrasts remain sensitive to the lower fitting boundary.

##### Technical analysis of scan-encoded photon-delay structure in HIM

The photon records used for lifetime estimation were also analyzed to characterize photon-delay structure during raster acquisition (Fig. 4C and Fig. S4C). Across 216 ROIs, mean descriptor values were $1.78 \times 10^{-3}$, $7.63 \times 10^{-3}$, and $2.91 \times 10^{-3}$ $ns^2$ for WA, SR, and CCCP, respectively. At the field level, the mean descriptor was highest under succinate-supported conditions in all three independent experiments.

Because raster acquisition couples spatial position to acquisition time, this descriptor reflects combined spatial and temporal variations in photon delays rather than independently resolved temporal fluctuations. It therefore provides a complementary description of the same photon records and does not establish a separate temporal pH spectrum.

### Supplementary methods

#### Experimental design and biological material

Mitochondria were isolated from G-8 (G8) cells, an adherent myoblast line derived from fetal mouse skeletal muscle (Mus musculus; ATCC CRL-1456; RRID:CVCL_3822). Cells were used at passage 5 and grown to approximately 90% confluence at 37°C in a humidified 5% $CO_2$ incubator. The DMEM-based culture medium was the same as in our previous study (30), containing high-glucose DMEM, 10% fetal bovine serum, 2 mM L-glutamine or GlutaMAX, sodium pyruvate, and 1% penicillin–streptomycin. Each experiment used one large culture dish per incubation medium.

The main IRM study comprised three independent experiments conducted on separate days. Each experiment included all four incubation media and all three bioenergetic conditions. Mitochondria were isolated in parallel in HIM, with one medium-specific preparation from each culture dish. Within each medium, aliquots from the same preparation supplied the baseline, succinate-supported, and uncoupled conditions, which were imaged on separate coverslips (Fig. 1D). Conditions were therefore matched within each experiment and medium, while the images sampled different organelles. Uncoupled preparations received succinate and rotenone before CCCP.

The main fluorescence-guided IRM dataset contained 36 recordings, with three recordings per medium–condition combination, and 4,857 analyzable ROIs. The recording-level comparison of normalized pixel relationships (Fig. 3D) used the 24 baseline and succinate-supported recordings containing 4,093 ROIs. The additional control analysis used IRM-defined ROIs in recordings acquired without TMRM from three independent mitochondrial isolations (Fig. S5). The control display contains 36 different source recordings and 6,785 ROIs, with three recordings per medium–condition group; recording assignments and analysis procedures are detailed in Supplementary Methods. FLIM was performed on a separate HIM cohort comprising 216 ROIs in 68 fields from three independent experiments (Table S1). The cryo-ET example in Fig. 1A came from a separate preparation of mito-BFP-labeled mitochondria in HIM buffer; cryogenic fluorescence imaging, tomographic acquisition, and reconstruction are described in the main Methods.

#### Mitochondrial isolation and incubation media

Mitochondrial isolation followed the differential centrifugation procedure described previously (30). All isolation steps were performed on ice, and centrifugation was performed at 4°C. Cells were collected in ice-cold phosphate-buffered saline and pelleted at 450 × g for 3 min. The cell pellet was resuspended in 200 μl of ice-cold HIM and disrupted by 15 passages through a 25-gauge needle. Nuclei and cellular debris were removed by centrifugation at 1,000 × g for 10 min, and mitochondria were subsequently pelleted at 10,000 × g for 15 min. The mitochondrial fraction was washed in HIM, clarified again at 1,000 × g for 10 min, and pelleted at 10,000 × g for 15 min. After removal of the final supernatant, each mitochondrial pellet was resuspended in 50 μl of the assigned incubation medium. Mitochondrial protein concentration was not measured. For IRM measurements, approximately 2–3 μl of the mitochondrial suspension was introduced into each imaging chamber.

HIM contained 200 mM mannitol, 70 mM sucrose, 10 mM HEPES, 1 mM EGTA, and 1 mM $MgCl_2$, pH 7.5. The sucrose-based media contained 130 mM sucrose (HYPO), 270 mM (ISO), or 370 mM (HYPER), together with 10 mM HEPES, 1 mM EGTA, and 1 mM $MgCl_2$. Their pH was adjusted to 7.5 with Tris base. No KCl or NaCl was intentionally added. The osmolarities of HYPO, ISO, and HYPER were measured experimentally and were approximately 150, 290, and 390 mOsm, respectively.

For each experiment, four mitochondrial pellets were prepared in parallel. After the final HIM supernatant was removed, each pellet was resuspended directly in HIM, ISO, HYPO, or HYPER. Thus, the incubation medium was introduced in the tube before the mitochondria were placed on the coverslip. For IRM, TMRM was added to the assigned medium and the preparations were incubated for approximately 10 min before attachment. Preparations were held on ice for approximately 10 min after isolation; attachment, metabolic treatments, and imaging were performed at room temperature. Samples remained in their assigned medium during treatment and imaging. The sucrose series spans different measured osmotic concentrations, whereas comparison with HIM also changes the principal osmolyte composition.

#### Two-glass chamber and mitochondrial attachment

The chamber-facing surface of a square coverslip was coated with 0.01% (wt/vol) poly-L-lysine (PLL; P8920, Sigma-Aldrich), as used previously (30). Coating was performed for 1.5 h before the experiment, after which the excess PLL solution was aspirated. Succinate, rotenone, and CCCP were added directly to the mitochondrial suspension, according to the respective bioenergetic condition, before application to the coverslip. Two parallel Parafilm strips supported the coated coverslip above a larger rectangular microscope slide, forming a shallow liquid chamber (Fig. 1C). The mitochondria adhered to the PLL-coated underside of the upper coverslip, and the assigned incubation medium filled the gap beneath them. The objective was positioned above the chamber, with immersion oil between the objective and the exterior upper surface of the coverslip.

#### Bioenergetic conditions and fluorescence markers

Baseline preparations (WA) received no added respiratory substrate or inhibitor. Succinate-supported preparations (SR) contained 10 mM succinate (disodium salt hexahydrate; S2378, Sigma-Aldrich) and 1.5 μM rotenone (R8875, Sigma-Aldrich), providing complex II-linked electron input while inhibiting complex I. Uncoupled preparations received 1 μM CCCP (C2759, Sigma-Aldrich) following the addition of succinate and rotenone. Rotenone and CCCP stock solutions were prepared in dimethyl sulfoxide (DMSO). Both IRM and FLIM measurements began approximately 2 min after the addition of succinate and rotenone or the subsequent addition of CCCP. All treatments and measurements were performed at room temperature.

Mitochondria used for IRM experiments were isolated from G8 cells stably expressing mito-BFP. The construct encoded TagBFP fused to the mitochondrial presequence of yeast cytochrome c oxidase subunit IV under a CMV promoter. All preparations in the main IRM dataset contained 0.5 μM tetramethylrhodamine methyl ester (TMRM; T668, Thermo Fisher Scientific/Invitrogen). TMRM was added after resuspension of the mitochondrial pellet in the assigned incubation medium, followed by approximately 10 min of incubation protected from light. TMRM fluorescence images were used to define ROI masks and fixed spatial weights for WA and SR, whereas mito-BFP fluorescence images were used for CCCP.

#### IRM acquisition and spatial reference images

IRM detects interference between light reflected at the coverslip–medium interface and light returned by the specimen (31, 32). Fluorescence reference images defined the mitochondrial ROIs and fixed spatial weights, whereas temporal fluctuation signals were extracted from the IRM movies (Fig. 1C).

Images were acquired in epi-reflection mode on an Olympus BX62 using a 50:50 beam splitter, a UPlanApo 100×/1.35 NA oil-immersion objective, and an Andor Neo sCMOS camera. Epi-illumination passed through an AT540/30 filter (540-nm center; 30-nm bandwidth) with a 50% reflecting mirror. All 36 main IRM recordings contained 400 frames acquired at approximately 60.0154 frames $s^{-1}$ with 16.636-ms exposures. Frame timing was retained in the 16-bit TIFF metadata and used for the Fourier calculations. For the HIM SR R03 worked example (Figs. 1E, 3A, and S2), the spatial calibration was 0.05934 μm per recorded pixel. Camera binning varied among recordings (Fig. 3B, D). Fluorescence reference images were acquired separately with 1-s exposures. Recording-specific image dimensions, timing, and accepted analysis intervals will be provided in the acquisition manifest.

#### Membrane-potential-sensitive JC-1 measurements

JC-1 fluorimetry was adapted from the published procedure (30), using 1 μM JC-1 and 200 μl per well in the present study. Mitochondria in ice-cold HIM were loaded with JC-1 (T3168, Thermo Fisher Scientific/Invitrogen) for 10–15 min on ice, protected from light, and washed once at approximately 5,500 × g for 10 min at 4°C. Samples were measured by top-read fluorescence in black, flat-bottom 96-well plates. The green monomer channel used excitation/emission near 485/530 nm, and the red aggregate channel used excitation/emission near 540–545/590–595 nm, following the published assay.

Buffer-plus-dye blanks were subtracted separately from the red and green channels. The red/green ratio was calculated for each well before averaging technical replicates to give one value per mitochondrial isolation. The published technical-replicate scheme was retained, with six wells per condition (30). Figure 2D shows three isolation-level observations per condition, summarized by the mean ± SD. Comparisons were made within each medium, and the ratios were interpreted as relative polarization-sensitive measurements.

#### Fluorescence-guided candidate detection and mask refinement

Fluorescence images were locally background-corrected, and segmentation thresholds were determined from a robust estimate of fluorescence noise ($\sigma$). Candidate maxima exceeded $5\sigma$, with support and core thresholds defined as $2.5\sigma$ and the greater of $2.5\sigma$ or 50% of the background-corrected peak intensity, respectively. Initial candidate areas ranged from 5 to 400 native pixels. Marker-controlled watershed segmentation was applied to mito-BFP images but not to TMRM images.

Additional candidates were identified by multiscale detection at scales of 1, 1.6, 2.5, and 3.8 pixels, requiring detection at two or more scales, a 35% response contour, and an area of 7–400 pixels. Gaussian-template matching was performed at scales of 1.2, 1.8, 2.7, 4, and 6 pixels. Fluorescence-guided candidate ROIs were subsequently reviewed manually and without blinding, allowing contour correction or replacement, object addition, and revised inclusion or exclusion decisions. For TMRM-based ROIs, this manual review used overlaid TMRM and IRM images, so both channels informed the final boundaries. Field-specific translations mapped the final masks to the corresponding IRM coordinates. The masks remained fixed during motion correction and temporal quality control. Mask geometries, registration shifts, source identifiers, and manual selection records were retained.

#### IRM registration and accepted intervals

Global translational motion was corrected in 18 of the 36 IRM recordings. Motion correction was applied when the measured displacement span exceeded 0.75 native pixels. Phase correlation provided the initial displacement estimate, followed by translation-only enhanced correlation coefficient (ECC) alignment to the mean image of the original recording. The resulting displacements were applied by Fourier shifts, with a four-pixel boundary guard.

Temporal quality control used displacement and brightness-change criteria. The recorded thresholds included a displacement step of 0.75 pixels, a patch-step tolerance of 0.5 pixels, and a relative brightness change of 0.25%, with an additional noise-based threshold of eight median absolute deviations (MAD). Event padding comprised six frames. Previously identified startup transients and severe displacement artifacts were also excluded.

Candidate 128-frame windows began at zero-based frames 0, 64, 128, 192, and 256. Accepted windows were combined into a single continuous interval, counting overlapping frames only once. Discontinuous intervals were rejected rather than concatenated or interpolated. A single untapered FFT was calculated for each pixel without Welch averaging or zero-padding. Accepted intervals comprised 128, 192, 256, 320, or 384 frames. ROIs containing fewer than two pixels, nonpositive mean pixel intensities, or nonpositive local band power were rejected by the analysis implementation. Of the 4,890 selected ROIs, 4,857 had eligible continuous intervals; the remaining 33 were unavailable because of boundary restrictions.

The worked example HIM SR R03:160 in Figs. 1E, 3A, S2, and S3 uses a separately saved 32-pixel illustrative mask whose boundary was selected manually using overlaid TMRM and IRM images; its population-analysis mask contains 70 pixels. Eleven examples in Fig. 3B use their population-analysis masks. The HYPO CCCP R03:NEW_BFP_05 example uses a separate 34-pixel illustrative mask, is not included in the 4,857-ROI population, and has provisional mitochondrial identity because of weak mito-BFP support. All illustrative masks were analyzed using the same spectral calculation procedure.

The registration parameters, displacement vectors, ROI masks, temporal eligibility records, and spectral analysis code will be provided with the source data.

#### Fractional intensity and Fourier normalization

Registered pixel intensities were linearly detrended over the complete accepted interval and divided by the original interval mean.

$$x_i[k] = \frac{I_i[k] - \hat{I}_i[k]}{\mu_i}.$$

Here i indexes the N retained pixels in the ROI, and k indexes the L frames in its accepted continuous interval; N and L are pixel and frame counts, respectively. $I_i[\mathrm{k}]$ is the registered intensity of pixel i at frame k, $\hat{I}_i[\mathrm{k}]$ is its fitted linear trend over the accepted interval, and $\mu_i$ is the arithmetic mean of the original registered intensities over that interval, before detrending. The hat marks the fitted trend. $I_i$, $\hat{I}_i$, and $\mu_i$ have camera-intensity units; subtracting the trend and dividing by $\mu_i$ gives the dimensionless fractional-intensity trace $x_i[\mathrm{k}]$. Multiplication of $x_i$ by 100 expresses the trace in percent. Nonpositive means and nonfinite inputs were rejected.

A single real FFT was calculated for each accepted pixel trace. Its one-sided, density-scaled coefficient was

$$Z_i(f) = \sqrt{\frac{c(f)}{f_s L}}\, \mathrm{FFT}\{x_i\}(f).$$

$Z_i(\mathrm{f})$ is the complex Fourier coefficient of pixel i’s dimensionless fractional-intensity trace $x_i$, scaled to a one-sided spectral density. $\mathrm{FFT}\{\cdot\}$ denotes the fast Fourier transform of the complete accepted trace, and f is frequency in hertz on its native frequency grid. The sampling rate $f_s$ is taken from camera metadata and has units of frames $\mathrm{s}^{-1}$ (Hz); L is the accepted frame count. The dimensionless one-sided factor c(f) is 2 for positive frequencies with a negative-frequency partner, and 1 at zero frequency and, when L is even, at the Nyquist frequency $f_s/2$. The square-root prefactor supplies the density normalization. $Z_i$ has units of $\mathrm{Hz}^{-1/2}$ for a dimensionless input, so its squared modulus $|Z_i(\mathrm{f})|^2$ is a spectral density in fractional-intensity squared per hertz. Native frequency spacing is $f_s/\mathrm{L}$. The FFT used the original temporal sampling without tapering, zero-padding, or temporal resampling.

#### Static fluorescence weights and collective spectrum

Static spatial weights were derived from the TMRM reference image for WA and SR recordings and from the mito-BFP reference image for CCCP recordings. Fluorescence intensities were corrected by subtracting the minimum intensity of the entire image and normalized within each ROI:

$$g_i = F_i - F_{min}, w_i = \frac{g_i}{\sum_{j=1}^{N} g_j}.$$

Here, $F_i$ is the fluorescence intensity at pixel $i$, $F_{min}$ is the whole-image minimum, and $N$ is the number of retained ROI pixels. The resulting weights $w_i$ are dimensionless, nonnegative, sum to one, and remain fixed throughout the recording.

Using the density-normalized Fourier coefficients $Z_i(f)$, we defined the pixel autospectrum $A_i(f)$, the fluorescence-weighted mean-trace spectrum $M(f)$, and its individual-pixel contribution $D(f)$:

$$A_i(f) = \left| Z_i(f) \right|^2,$$

$$M(f) = \left| \sum_{i=1}^{N} w_i Z_i(f) \right|^2, D(f) = \sum_{i=1}^{N} w_i^2 A_i(f).$$

The collective spectrum was obtained by subtracting the individual-pixel contributions:

$$S(f) = M(f) - D(f).$$

The squared weights in $D(f)$ ensure exact removal of the individual-pixel terms, leaving only cross terms between distinct pixels:

$$S(f) = 2 \sum_{i<j} w_i w_j \Re \{ Z_i(f) Z_j^*(f) \}.$$

Here, the asterisk denotes complex conjugation, and the summation includes each distinct pixel pair once. All spectra have units of fractional-intensity squared per hertz and are converted to $\%^2/\mathrm{Hz}$ by multiplication by $10^4$.

Positive and negative cross-spectral contributions were retained without clipping or taking absolute values. No external blank spectrum was subtracted. The collective spectrum therefore reflects both specimen fluctuations and any measurement noise correlated across pixels.

The collective spectrum depends on both the pixel fluctuations and their spatial weights. For identical fractional-intensity traces $u$ at all ROI pixels,

$$S(f) = \left( 1 - \sum_{i=1}^{N} w_i^2 \right) A_u(f),$$

where $A_u(f)$ is the autospectrum of the common trace. Uniform scaling of the baseline-subtracted fluorescence intensities leaves the normalized weights unchanged, whereas changes in their spatial distribution can affect the collective spectrum.

We define the collective IRM signal (C-IRM) as the signed 1–20-Hz integral of the collective spectrum. With the fractional-intensity normalization used above, its value in squared-percent units is

$$\text{C-IRM} = 10^4 \int\limits_{1\ Hz}^{20\ Hz} S(f)\ df.$$

The factor $10^4$ converts fractional-intensity squared to $\%^2$. Equivalently, C-IRM is the direct band integral when $S(f)$ is expressed in $\%^2\ \mathrm{Hz}^{-1}$, as in the figures. Positive and negative spectral contributions enter without clipping, so C-IRM quantifies their net reinforcement or cancellation over the analyzed frequency band. C-IRM is the scalar outcome used for the condition comparisons in Figure 2C and Figure S5.

#### Pixel maps and normalized pair relationships

Each pixel was assigned a signed spectral contribution to the collective spectrum:

$$q_i(f) = w_i \; \Re \left\{ Z_i(f) \left[ \sum_{j=1}^{N} w_j Z_j(f) \right]^* \right\} - w_i^2 A_i(f).$$

Here, $q_i(f)$ is the cross-spectral contribution of pixel $i$, and subtraction of $w_i^2 A_i(f)$ removes its individual-pixel term. The contributions sum to the collective spectrum, $\sum_i q_i(f) = S(f)$, and have the same units of fractional-intensity squared per hertz. Local band power and the two spatial-map quantities were defined as follows:

$$d_i = \int\limits_{1\ Hz}^{20\ Hz} A_i(f) \; df, \qquad P_i = 10^4 d_i,$$

$$Q_i = 10^4 N \int\limits_{1\ Hz}^{20\ Hz} q_i(f) \; df.$$

The factor $10^4$ converts fractional-intensity squared to percent squared. $P_i$ describes local fluctuation power, including measurement noise, whereas $Q_i$ retains the signed cross-pixel contribution. Scaling by $N$ ensures that the arithmetic mean of $Q_i$ across the ROI equals C-IRM in $\%^2$.

To compare pixel relationships independently of local fluctuation amplitude, each Fourier coefficient was normalized by the square root of its own unbinned 1–20-Hz band power. The mean normalized pair co-spectrum was calculated as

$$R(f) = \frac{1}{N(N-1)} \sum_{i \neq j} \frac{\Re \left\{ Z_i(f) Z_j(f)^* \right\}}{\sqrt{d_i d_j}}.$$

The sum includes all $N(N-1)$ ordered off-diagonal pixel pairs, with equal pair weights and no fluorescence weighting. $R(f)$ has units of $Hz^{-1}$, and its 1–20-Hz integral gives the dimensionless ROI correlation $\rho$. In the correlation maps, each pixel is assigned its mean band-integrated correlation with the other $N-1$ pixels. The arithmetic mean of these pixelwise values equals the ROI-level $\rho$.

#### Band integration and lag representation

Band integrals used the native frequency grid, trapezoidal integration, and linear interpolation at exact integration limits. The collective lag signal was

$$B(t) = 10^4 \int_{1\,\mathrm{Hz}}^{20\,\mathrm{Hz}} S(f) \cos(2\pi f t) \, df.$$

$B(t)$ is the cosine-transform lag representation of the signed collective spectrum $S(f)$, integrated over 1–20 Hz and multiplied by $10^4$ to give $\%^2$. Here $t$ is lag in seconds and $f$ is frequency in hertz. Integration used 12-point Gaussian quadrature on each interval of the piecewise-linear native spectrum. Figure 3 evaluates B at 501 lags from 0 to 0.5 s. These points set the density of the plotted curve; acquisition resolution remains that of the original recording. At zero lag,

$$B(0) = \frac{1}{N} \sum_{i=1}^{N} Q_i.$$

B(0) is the value of the collective lag signal at $t = 0$, where the cosine factor is one; it equals C-IRM in $\%^2$. In the displayed identity, i indexes the N retained ROI pixels, $Q_i$ is the scaled signed contribution of pixel i in $\%^2$, and $(1/N)\sum_i Q_i$ is their arithmetic mean. B(t) is the lag-dependent representation, whereas C-IRM is the scalar band-integrated outcome. The lag curves were calculated directly by spectral integration. The next equation defines a separate dimensionless low-frequency-excess outcome, T, from the normalized pair co-spectrum R(f):

$$T = \int_{1\,\mathrm{Hz}}^{5\,\mathrm{Hz}} R(f)\,df - \frac{4}{15} \int_{5\,\mathrm{Hz}}^{20\,\mathrm{Hz}} R(f)\,df.$$

T is the dimensionless low-frequency excess. R(f) is the mean normalized pair co-spectral density in $Hz^{-1}$, f is frequency in hertz, and df denotes integration with respect to frequency. The first integral covers 1–5 Hz, a width of 4 Hz; the second covers 5–20 Hz, a width of 15 Hz. Multiplication of the second integral by 4/15 places the two contributions on the same bandwidth scale. Equivalently, T is 4 Hz times the difference between the mean normalized co-spectral densities in the two bands. $T > 0$ indicates greater mean density in 1–5 Hz, $T = 0$ indicates equal mean densities, and $T < 0$ indicates lower mean density in that band. Both integrals and their bandwidth-corrected difference are dimensionless.

#### Population summaries and figure displays

ROI spectra were averaged within each recording, followed by equal weighting of the three recordings per medium–condition group. Native frequency grids were aligned by linear interpolation onto a common grid comprising all original frequency nodes within 1–20 Hz and the exact band boundaries. This procedure preserved the piecewise-linear spectral integrals without increasing the underlying frequency resolution. Figure 2C displays individual ROI C-IRM values and the arithmetic mean of the three recording means.

For visualization in Fig. 2B, condition-averaged spectra were integrated over nineteen nonoverlapping 1-Hz bins spanning 1–20 Hz and divided by the bin width. The resulting values were connected linearly at the bin centers, with constant extensions to the band boundaries. This representation preserved C-IRM. All quantitative calculations, including C-IRM, spatial maps, correlations, and lag curves, used unbinned spectra. Both native and display spectra will be provided with the source data.

Figures 2B and 2C use signed asinh scales (inverse hyperbolic sine transformation, approximately linear near zero and logarithmic in magnitude at large absolute values) with scale parameters of $0.0005\ \%^2\ Hz^{-1}$ and $0.005\ \%^2$, respectively. Spatial maps in Fig. 3 are displayed in 15 × 15 native-pixel windows without interpolation, with camera sampling modes indicated in panels B and D. Common color limits for P, Q, and ρ are 0–10 $\%^2$, −0.8 to 0.8 $\%^2$, and −0.2 to 0.2, respectively. The Q maps use an asinh scale parameter of 0.05 $\%^2$. Pixels outside the ROI masks are displayed in a uniform neutral color. All lag curves span 0–0.5 s, with common vertical limits of −0.04 to 0.16 $\%^2$ in Fig. 3C and an expanded vertical scale for the worked example in Fig. 3A.

#### IRM-only analysis of control recordings

Mitochondrial candidates were identified directly from the temporal mean IRM image using a difference-of-Gaussians filter with standard deviations of 1.2 and 5 pixels on the analysis grid, normalized by a local illumination estimate obtained using Gaussian smoothing with a standard deviation of 20 pixels. Both positive and negative contrast candidates were considered. The detection threshold was the greater of 3.5 robust noise standard deviations or 0.0015 fractional contrast. Noise was estimated as the median absolute deviation divided by 0.67449.

Candidate core areas ranged from 6 to 100 pixels, with a maximum aspect ratio of 3.5 and a minimum center-to-center separation of 12 pixels. Each accepted center defined a circular ROI with a radius of three pixels on the analysis grid, comprising 29 pixels with uniform spatial weights.

Whole-field translation and brightness changes were screened using the registration and temporal-quality criteria described above. All ROIs within a recording used the same retained continuous interval, obtained from accepted 128-frame windows with a 64-frame stride; overlapping frames were counted once. A single untapered FFT was calculated over this interval after linear detrending and normalization by each pixel’s interval mean. The signed collective spectrum was calculated as the spectrum of the uniformly weighted mean trace minus the sum of the individual-pixel spectra multiplied by the squared pixel weights. C-IRM was calculated by trapezoidal integration over 1–20 Hz on the native frequency grid, with linear interpolation at the band boundaries and conversion to $\%^2$. ROI C-IRM values were averaged within each recording, followed by equal weighting of the three recording means per medium–condition group. Negative values were retained.

The control dataset comprised 36 distinct recordings and 6,785 ROIs, with three recordings per medium–condition group. The medium and treatment associated with each source filename, acquisition metadata, ROI identifiers, and accepted frame intervals will be provided with the source data. The recordings were acquired without TMRM and represent three independent mitochondrial isolations.

ROI dimensions and filter widths were specified on the grid used for analysis. Except for J29_001_BIN2, measurements used the recorded pixel grid. For J29_001_BIN2 (HYPO/CCCP), acquired with finer detector sampling, nonoverlapping 2 × 2 pixel blocks were averaged before quality control, segmentation, and spectral analysis, reducing the images from 350 × 350 to 175 × 175 pixels. Arithmetic means were calculated in floating point without interpolation or rounding. This matches nominal detector-pixel sampling under the assumption of unchanged optical magnification; noise equivalence between software averaging and hardware binning was not established. This recording contributed 22 ROIs from zero-based frames 64–383. Fluorescence intensities were not used to define ROIs or their spatial weights.

#### BCECF sample preparation and acquisition

Fluorescence lifetime imaging (FLIM) was performed on a separate set of mitochondria isolated from G8 cells stably expressing mitochondrially targeted dsRed and maintained in HIM. BCECF, 2′,7′-bis-(2-carboxyethyl)-5-(and-6)-carboxyfluorescein, was prepared as a stock solution of its acetoxymethyl ester (BCECF-AM) in dimethyl sulfoxide (DMSO). Isolated mitochondria were incubated with approximately 5 μM BCECF-AM for 20 min on ice, protected from light. The mitochondrial suspension was then applied to a PLL-coated coverslip and allowed to attach for 15 min. Unbound dye and unattached mitochondria were removed by gently rinsing the coverslip three times with HIM using a pipette. Metabolic treatments and FLIM acquisition were performed at room temperature, with measurements beginning approximately 2 min after the addition of succinate and rotenone or the subsequent addition of CCCP. DsRed reference images were used to assess the spatial correspondence between mitochondrial objects and BCECF fluorescence (Fig. 4A). Figure S1 shows dsRed fluorescence in G8 cells and isolated mitochondria.

Fluorescence images and lifetime measurements were acquired on a Leica TCS SP8 confocal system mounted on a DMI8-CS microscope, using an HC PL APO CS2 63×/1.40 NA oil-immersion objective and LAS X 3.5.2.18963. BCECF was excited at 488 nm with the white-light laser and detected at 520–550 nm using HyD SMD 1. The dsRed reference images used 561-nm excitation and 570–620-nm detection with HyD SMD 3.

Time-tagged photon records were acquired with a PicoHarp 300 (PicoQuant) in T3 mode, which records photon microtime, synchronization-pulse count, and detector channel. The native photon-delay bin width was approximately 8 ps, and the recorded synchronization rate was approximately 38.98 MHz. Each of the 68 PicoQuant unified time-tagged (PTU) files contained one complete 128-line raster. These records were reconstructed as 128 × 128 images while conserving the recorded photon counts. Supplementary Methods describe the acquisition headers and scan timing.

#### FLIM acquisition, photon reconstruction, and spatial assessment

Archived LIF headers comprised 207 optical-image records covering all 68 fields. Of these, 60 were labelled FLIM Run and specified 128 × 128 sampling, a nominal pixel dwell time of 1.953125 ms, a pinhole of approximately 1 Airy unit, disabled detector time gating, and no line or frame averaging. Green and red reference images used a nominal pixel dwell time of 4.875 μs and the excitation and detection wavelengths listed under BCECF sample preparation and acquisition above.

PicoHarp 300 T3 photon events, macrotime overflows, and raster markers were decoded using the record type and time calibration in each PTU header. Detector channel 1 was used without pooling channels. Line-start and line-stop markers defined 128 complete, nonoverlapping active lines, forming one unidirectional 128 × 128 raster per file. Photons were assigned to native pixels using the recorded sinusoidal scan correction of 0.8. For normalized pixel-edge coordinates $x = 0, 1/128, \ldots, 1$, the fractional line-time edges were calculated as

$$\frac{1 + \frac{\arcsin\left(0.8\left(2x - 1\right)\right)}{\arcsin\left(0.8\right)}}{2}.$$

The reconstruction preserved acquisition orientation and photon counts. Summed active-line times were 37.384–37.415 s, and elapsed times from the first line start to the final line stop were 127.3608–127.3629 s. Actual line markers and photon timestamps, rather than nominal dwell-time products, were used for reconstruction and temporal calculations. Reconstructed counts and retained photon events were checked against the archived native arrays.

For the secondary photon-delay descriptor, $D_i$ was the native microtime-bin index multiplied by the bin width (approximately 0.008 ns), without reduction modulo the synchronization period. The corresponding acquisition time $T_i$ was calculated from the overflow-corrected macrotime counter using the header synchronization period (25.6567618–25.6573937 ns), relative to the first raster-line start, and expressed in seconds. Paired photon delays, acquisition times, and native pixel indices were retained. No lifetime-tail gate, per-photon pH conversion, or concatenation across fields was applied to this descriptor. Phase alignment for lifetime fitting was performed separately.

#### ROI masks and retrospective optical-support assessment

ROIs were selected and outlined manually from overlaid BCECF and dsRed images, using spatial correspondence between the two signals. The resulting masks were archived in native-pixel coordinates. After review of connectivity and object separation, the analysis included 216 ROIs: 86 WA, 68 SR, and 62 CCCP. Mask provenance and retrospective optical-support checks are described in Supplementary Methods. Figure 4A examples were selected using spatial and fluorescence criteria independently of their lifetime and photon-delay values.

ROIs were originally selected manually from overlaid BCECF and dsRed images. Masks recovered from the archived ROI-review and manual-segmentation interfaces preserved native pixel indices, source-field identities, and channel-review records. Subsequent geometry review removed one disconnected pixel and excluded one unresolved composite mask, leaving 216 connected ROIs. The original masks and amendments will be provided with the source data.

Retrospective optical-support assessment combined reference-image registration with the physical LIF channel geometry. Masks retained their original native-pixel coordinates, indexed as $128\,y+x$ from zero. Saved channel-display alignments did not shift the analysis masks. Reference-to-photon registration used square-root-transformed images filtered by differences of Gaussian smoothings (standard deviations of 0.7 and 4 pixels). Integer translations within ±8 pixels were assessed by normalized cross-correlation over the overlap. Accepted registrations required a maximum correlation of at least 0.30, a margin of at least 0.05 over alternatives more than 2 pixels from the optimum in either coordinate, and an optimum inside the search boundary. Physical channel-origin offsets were incorporated after checking sampling and rotation compatibility.

Native dsRed images fully covered 138 ROIs, partially covered 3, and did not cover 75; 110 of the fully covered ROIs had positive local red support. Registration was accepted in 65 of 68 fields; the other three contained 11 ROIs. Eleven ROIs touched image boundaries, and 172 of 216 had a local photon-excess signal-to-noise ratio (SNR) of at least 3. These annotations defined a retrospective sensitivity analysis without changing the full cohort.

Local signal was assessed against a surrounding ring obtained by four successive four-connected binary dilations of the ROI, excluding the ROI and its first dilation. Let $n_m$ and $n_r$ denote ROI and ring pixel counts and $S_m$ and $S_r$ their summed photon counts. Local photon-excess SNR was defined as

$$\mathrm{SNR} = \frac{S_m - \left(n_m / n_r\right) S_r}{\sqrt{max\left(1, S_m + \left(n_m / n_r\right)^2 S_r\right)}}.$$

Positive red support required the ROI mean intensity to exceed the ring mean and the ROI maximum to exceed the ring median. Figure 4A examples were selected from connected, non-boundary ROIs with complete dsRed coverage, accepted red mapping and green-image registration, positive red support, and SNR $\geq 3$. Selection maximized the product of red and photon enrichment within each condition, where enrichment was the ratio of the ROI mean plus 0.1 to the ring mean plus 0.1, capped at 8 for each channel. Ties were resolved by field and object identifiers. Lifetime and photon-delay outcomes were not used in this selection.

Representative images in Fig. 4A are 14 × 14 pixel crops (physical LIF pixel pitch, 0.288317734375 μm). Each channel was displayed linearly from zero to the 99.8th percentile of its original 24 × 24 pixel context crop, with a minimum upper limit of one intensity unit. These display limits were retained after cropping. Images used nearest-neighbor sampling, 1-μm scale bars, and no ROI outlines; native saturation in the WA red image was retained.

#### Apparent lifetime estimation

To compare late-decay kinetics on a common basis, all ROIs and conditions were fitted over the same 8.5–18.5-ns interval relative to the field-wide fluorescence peak. This interval excludes the peak and early decay while retaining a 10-ns segment within the approximately 25.66-ns excitation period.

Photon-delay histograms were summed within each ROI. A common timing reference for each field was defined by the peak of its full native histogram after a nine-bin moving sum. Native bin-start phases were shifted relative to this peak and reduced modulo the synchronization period, retaining the actual bin widths, including any partial terminal bin. Bins with centers satisfying $8.5 \leq t < 18.5$ ns were grouped into nominal 0.128-ns analysis bins using $\lfloor (t - 8.5) / 0.128 \rfloor$. Photon counts and actual bin widths were summed, retaining zero-count bins.

The expected photon count in analysis bin $j$ was modeled as

$$\mu_j = \sum_{b \in j} \Delta t_b \left[ A \exp\left(-\frac{t_b}{\tau}\right) + B \right].$$

Here, $t_b$ is the center of native bin $b$ relative to the field peak, $\Delta t_b$ is its actual width, and $\tau$ is the apparent tail lifetime. All three time quantities are in nanoseconds. The nonnegative parameters $A$ and $B$ are the exponential amplitude and constant background, respectively, in photons per nanosecond. The model was fitted directly to the tail histogram using a Poisson likelihood, without instrument-response convolution.

The likelihood was profiled over the total expected photon count and the background fraction, with the total count fixed at its maximum-likelihood estimate. The lifetime was optimized in $\log \tau$ over 0.05–50 ns using a 13-point grid to bracket bounded minimization, comparing candidate minima and endpoints. At each candidate lifetime, the background fraction was optimized over [0, 1], including both boundaries. Solver tolerances are specified in the analysis code.

Conditional 95% profile-likelihood intervals were calculated using the one-parameter asymptotic likelihood-ratio threshold of 3.841459 for twice the increase in negative log-likelihood. The background fraction was reoptimized at each lifetime. Intervals extending beyond the search limits were reported as open at the corresponding boundary. All 216 lifetime estimates were finite and away from the search boundaries; 215 intervals were finite. One SR ROI (383 total photons, 26 tail photons, $\tau = 4.14$ ns) had an unresolved upper limit within the 50-ns search range.

Fitted tail counts ranged from 15 to 1,662 for WA, 21 to 2,447 for SR, and 28 to 1,830 for CCCP, with respective medians of 236, 297, and 320.5 photons. All estimates were retained in Fig. 4B. Individual photon counts and profile-likelihood intervals will be provided with the source data.

BCECF reference measurements were performed in solution and analyzed using the same 8.5–18.5-ns fitting window. Measured solution references included 3.271 ns at pH 6.01, 3.671 ns at pH 7.01, and 4.114 ns at pH 8.30. The solution calibration characterizes the lifetime–pH relationship under the reference conditions and does not by itself establish that the same relationship applies within mitochondria. It therefore provides a reference for qualitative pH interpretation, while mitochondrial results are reported as apparent tail lifetimes in nanoseconds, without conversion to absolute matrix pH.

#### Lifetime sensitivity analyses

The retrospective optical-support analysis retained connected ROIs with complete coverage by the physically mapped dsRed image, accepted reference-image registration, positive local dsRed support, and a local photon-excess signal-to-noise ratio of at least 3. Selection was based on existing image-only annotations, independently of the fitted lifetime and the direction of condition differences. The full 216-ROI cohort remained the primary analysis. Table S5 reports retained counts and lifetime summaries by experiment, including the five-ROI E3 subset.

Sensitivity to the fitting window was evaluated by shifting one boundary of the original 8.5–18.5-ns interval at a time by 1 ns, yielding four alternative windows: 7.5–18.5, 9.5–18.5, 8.5–17.5, and 8.5–19.5 ns. All 216 histograms were refitted using the same field-wide phase origin, actual native bin widths, 0.128-ns nominal binning, monoexponential-plus-constant model, Poisson likelihood, and lifetime search range of 0.05–50 ns. The original estimates were reproduced before evaluating the alternative windows. All four alternatives preserved the pooled median ordering SR > WA > CCCP, although changing the lower boundary to 7.5 or 9.5 ns reversed the SR–WA difference in E1 or E2, respectively (Table S6).

Figure S4A–B shows decay fits and residuals for the three ROIs illustrated in Fig. 4A. For display only, observed and fitted counts were divided by the actual analysis-bin widths, including any partial terminal bin, to obtain photon counts per nanosecond. Signed Poisson deviance residuals were calculated from the original counts as

$$r = sign(y - \mu)\sqrt{2\left(y \ln\left(\frac{y}{\mu}\right) - y + \mu\right)}.$$

Here, $y$ is the observed photon count and $\mu$ is its fitted expectation within an analysis bin, with $y \ln(y/\mu) = 0$ when $y = 0$. The dimensionless residuals are positive when observed counts exceed fitted expectations and negative when they fall below them. Individual conditional profile-likelihood intervals will be provided with the source data.

#### Secondary photon-delay descriptor

For ROI-level analysis, all detector photons assigned to the retained pixels of each ROI were selected. For field-level analysis, photons were pooled over the union of retained ROIs, with each pixel included once. Let $N$ denote the number of selected photons, $D_i$ the native photon delay (ns), and $T_i$ the acquisition time (s) relative to the first raster-line start. The centered delays, $r_i = D_i - \overline{D}$, were calculated separately for each ROI or field union, where $\overline{D}$ is the mean of its selected photon delays.

The sample variance $s_D^2$, complex Fourier amplitude $A(f)$, squared sampling-window modulus $W(f)$, and corrected descriptor $H(f)$ were defined as

$$s_D^2 = \frac{1}{N-1}\sum_{i=1}^{N} r_i^2, \; A(f) = \frac{1}{N}\sum_{i=1}^{N} r_i \exp(2\pi i f T_i),$$

$$W(f) = \left|\frac{1}{N}\sum_{i=1}^{N} \exp(2\pi i f T_i)\right|^2, \; H(f) = |A(f)|^2 - \frac{s_D^2}{N}[1 - W(f)].$$

Here, $f$ is the frequency coordinate (Hz), and $i$ is the imaginary unit. The subtracted term is the exact conditional expectation of the squared Fourier amplitude under permutation of the observed photon delays over their fixed acquisition times. It was evaluated analytically without random permutation sampling. The quantities $s_D^2$ and $H(f)$ are expressed in $ns^2$, $A(f)$ in ns, and $W(f)$ is dimensionless. The signed descriptor $H(f)$ was evaluated at 0.5, 1.5, …, 19.5 Hz without normalization by frequency-bin width; it is not a power spectral density. Negative values were retained.

For Fig. 4C, photons were pooled and centered within each field union before calculating $H_{field}$. Curves show equally weighted field means, with interquartile ranges calculated at each frequency coordinate by linear percentile interpolation. Field-union pooling incorporates photon weighting and cross terms and is not an arithmetic average of ROI descriptors. For Fig. S4C, each point is the mean of the twenty $H_{ROI}$ values for one ROI. Colored bars show equally weighted ROI means and gray bars their interquartile ranges; all 102 negative ROI means were retained. The plotted $N$ counts ROIs rather than photons. Statistics were calculated in the original units. The asinh (inverse hyperbolic sine) display uses $H$ divided by a scale parameter of 0.002 $ns^2$, with tick labels in multiples of $10^{-3}$ $ns^2$.

A single raster couples spatial position to acquisition time. Across the 216 ROIs, active dwell times ranged from 4.4 to 112.7 ms, whereas the elapsed span between the first and last selected photons ranged from 1.003 to 6.011 s. The median squared sampling-window modulus evaluated at a 1-Hz frequency difference was 0.999858. The twenty frequency coordinates therefore represent strongly related samples of scan-encoded photon-delay structure, not independent frequency measurements or resolved biological oscillations.

Fields and ROIs were nested within three independent experiments. The pooled ROI mean and median descriptor were highest under SR, although the ROI-level means followed a different ordering in E1. At the field level, the SR mean was highest in all three experiments. Experiment membership, within-experiment contrasts, and alternative experiment-weighting summaries will be supplied with the source data. The descriptor and apparent lifetime are complementary summaries of the same photon records, rather than independent measurements.

#### Statistical analysis

For the main IRM summaries, ROI spectra and C-IRM values were averaged within each recording. Each medium–condition group contained three recordings, whose means were weighted equally. Figure 2C displays individual ROI C-IRM values, the three recording means, and their mean. ROIs are subsamples within recordings. Table S2 reports recording-level summaries and between-recording standard deviations. IRM group comparisons were descriptive, without inferential P values.

Figure S5 is a descriptive display of all retained control ROI C-IRM values and equally weighted recording means. Each group contains three source recordings, and n counts ROIs. The control dataset was obtained from three independent mitochondrial isolations. No hypothesis tests or P values are reported for this display.

JC-1 red/green ratios were compared within each medium using ordinary one-way ANOVA followed by Tukey-adjusted pairwise comparisons. The analysis used one value per independent mitochondrial isolation, with three isolations per condition. Different isolations supplied WA, SR, and CCCP, so the comparisons were unpaired. Table S3 reports the SR–WA contrasts, simultaneous 95% confidence intervals from Tukey’s honestly significant difference procedure, and adjusted pairwise P values. SR–WA is the succinate-supported mean minus the baseline mean. The numerical observations, comparison table, and executable calculation will be supplied in the Figure 2D source-data package.

For Figure 3D, normalized correlation, $\rho$, and low-frequency excess, T, were averaged within each of the 24 WA/SR recordings containing 4,093 ROIs. Here $\rho$ is the mean normalized relationship between distinct pixel traces over 1–20 Hz. T is the normalized pair co-spectrum integrated over 1–5 Hz minus its 5–20-Hz integral rescaled to the same bandwidth. Both metrics are dimensionless. The three-recording means in each medium–condition group were weighted equally. These comparisons are descriptive.

FLIM summaries were descriptive. Figure 4B gives each ROI equal weight and shows pooled medians and interquartile ranges; Table S4 reports medians for each experiment and condition. Interquartile ranges describe the spread of ROI estimates. Condition contrasts were differences between medians within each experimental series, with ROIs nested within fields and fields within experiments. Equal-field summaries first averaged ROI lifetimes within each field and then weighted fields equally within an experiment and condition. The full cohort was retained for the main analysis. A retrospective optical-support subset and four alternative tail windows are reported separately in Tables S5 and S6. For the photon-delay descriptor, Figure 4C weights fields equally and Figure S4C weights ROIs equally.

#### Computational workflow and reusable inputs

The spectral calculation is implemented in spectral_core.py. Its calculate function takes a time-by-pixel intensity array, the sampling rate in Hz, one fixed normalized weight per ROI pixel, and the accepted 128-frame window starts. It returns the collective spectrum, C-IRM, local-power and collective-contribution maps, normalized pixel correlations, and low-frequency excess. The input traces are registered intensities before the linear detrending and mean normalization performed by the function. They are not raw full-field camera movies.

Each recording-level NPZ file stores corrected_traces (frames × retained pixel columns), coordinates_irm_yx (row and column coordinates), keys (ROI identifiers), pixel_offsets and pixel_indices (the mapping from each ROI to trace columns), weights (fixed weights concatenated in ROI order), sampling_hz, and accepted_window_starts. Unused window-start entries are marked −1. For zero-based ROI index j, the offsets define a slice of pixel_indices and weights; the selected pixel indices address columns of corrected_traces. The analysis entry point also requires fluorescence_values, stored in the same concatenated ROI ordering as weights, and the scalar fluorescence_floor used to calculate those weights; it verifies this correspondence before analysis.

```
left, right = pixel_offsets[j:j + 2]
ix = pixel_indices[left:right]
raw = corrected_traces[:, ix]
w = weights[left:right]
result = calculate(raw, sampling_hz, w, accepted_window_starts[j])
```

The returned integral is C-IRM in $\%^2$; rho and temporal_excess are dimensionless. P and Q are in $\%^2$, and rho_pixels gives the dimensionless pixel correlation map. Pixel coordinates allow these arrays to be mapped back onto an ROI image. The function retains positive and negative values and rejects invalid or discontinuous temporal support rather than joining separated intervals.

To analyze new recordings, first establish the imaging calibration and medium/treatment labels, define and review the ROIs, register the images, and select continuous temporal intervals as described above. Store the resulting intensity traces, pixel-to-ROI mapping, weights, sampling rate, and accepted windows in this schema, then apply the same calculation. The IRM_Data_and_Code package will be made publicly available upon publication of the peer-reviewed article. It includes a standalone command-line entry point, code/analyze_npz.py, with input and output instructions, all 36 compact recordings, and a small measured example. Its outputs are per-ROI measurements and recording-level summaries; recording_metadata.csv supplies the medium and condition assignments used in the manuscript. Image acquisition, segmentation, and registration precede this numerical entry point. Recording summaries, rather than the pooled number of ROIs, provide the equally weighted observations for condition comparisons.

#### Supplementary image preparation

The images in Fig. 1E were obtained from HIM SR R03:160 and displayed in $15 \times 15$ native-pixel windows without additional contrast adjustment, smoothing, or denoising. At the spatial sampling of 0.05934 μm per pixel, the scale bar spans five pixels (approximately 0.3 μm). The lower traces and spectrum are schematic representations of the analysis; the corresponding numerical results are presented in Fig. S2.

Figure 2A uses separate acquisitions obtained in October. All channels were cropped using identical $15 \times 15$ pixel windows. The spatial calibration of 0.05934 μm per pixel was adopted from the Fig. 1E acquisition based on matching image dimensions ($500 \times 500$ pixels) and detector readout regions.

Figure S1 was assembled from 8-bit JPEG images of dsRed-expressing G8 cells and isolated mitochondria. Brightfield intensities were linearly rescaled from 20–125 to 0–255. Magenta fluorescence overlays were generated from the original grayscale dsRed intensities, with opacity proportional to intensity. Images were cropped to $2592 \times 1792$ pixels for cells and $647 \times 448$ pixels for isolated mitochondria. Scale bars were derived from the original image annotations, corresponding to 259 pixels per 100 μm and 65 pixels per 25 μm, respectively.

### Supplementary tables

Table S1. Sampling by modality and condition

Counts refer to analyzed ROIs in the main fluorescence-guided IRM dataset. Each medium–condition group contains three recordings, giving 36 recordings in total. Counts exclude the 33 ROIs without an eligible interval. The additional IRM-only collection is summarized separately in Figure S5. WA, baseline; SR, succinate-supported; CCCP, uncoupled.

| IRM medium | WA ROIs | SR ROIs | CCCP ROIs |
| --- | --- | --- | --- |
| HIM | 512 | 698 | 175 |
| ISO | 452 | 385 | 213 |
| HYPO | 443 | 261 | 159 |
| HYPER | 566 | 776 | 217 |
| Total | 1,973 | 2,120 | 764 |

| FLIM sampling in HIM | WA | SR | CCCP |
| --- | --- | --- | --- |
| Retained ROIs | 86 | 68 | 62 |
| Fields | 29 | 20 | 19 |
| Independent experiments | 3 overall | 3 overall | 3 overall |

The FLIM cohort contains three independent experiments, with fields and ROIs nested within experiments. JC-1 comparisons use three independent isolation-level observations per condition, with different isolations used for WA, SR, and CCCP.

Table S2. Recording-level summaries of the collective IRM signal (C-IRM)

Each row summarizes three recordings. Mean and SD are calculated from the three recording-level means of C-IRM and are expressed in $\%^2$. N is the number of recordings; ROIs is the pooled organelle count. The table is descriptive. Individual recording values will be provided in the source data.

| Medium | Condition | ROIs | N | Mean ($\%^2$) | SD ($\%^2$) |
| --- | --- | --- | --- | --- | --- |
| HIM | WA | 512 | 3 | 0.004604 | 0.004746 |
| HIM | SR | 698 | 3 | 0.044694 | 0.034230 |
| HIM | CCCP | 175 | 3 | 0.001745 | 0.001534 |
| ISO | WA | 452 | 3 | 0.011428 | 0.002795 |
| ISO | SR | 385 | 3 | 0.031184 | 0.024907 |
| ISO | CCCP | 213 | 3 | 0.002757 | 0.001744 |
| HYPO | WA | 443 | 3 | 0.011595 | 0.006457 |
| HYPO | SR | 261 | 3 | 0.005093 | 0.004688 |
| HYPO | CCCP | 159 | 3 | 0.003472 | 0.000781 |
| HYPER | WA | 566 | 3 | 0.020943 | 0.004389 |

| Medium | Condition | ROIs | N | Mean ($\%^2$) | SD ($\%^2$) |
| --- | --- | --- | --- | --- | --- |
| HYPER | SR | 776 | 3 | 0.025939 | 0.013567 |
| HYPER | CCCP | 217 | 3 | 0.004993 | 0.006156 |

Table S3. JC-1 isolation-level comparisons

JC-1 ratios are dimensionless. Tests use three isolation-level values per condition, with Tukey adjustment within each medium. SR–WA contrasts and simultaneous 95% confidence intervals are listed below. All WA–CCCP and SR–CCCP contrasts are positive; their adjusted P values are listed separately.

| Medium | SR − WA | 95% CI | Adjusted P |
| --- | --- | --- | --- |
| HIM | 0.736 | 0.634 to 0.838 | $1.35 \times 10^{-6}$ |
| ISO | 0.718 | 0.527 to 0.908 | $6.22 \times 10^{-5}$ |
| HYPO | −0.816 | −0.948 to −0.684 | $3.45 \times 10^{-6}$ |
| HYPER | 0.288 | 0.110 to 0.467 | 0.00609 |

| Medium | WA − CCCP adjusted P | SR − CCCP adjusted P |
| --- | --- | --- |
| HIM | $2.64 \times 10^{-4}$ | $1.80 \times 10^{-7}$ |
| ISO | 0.0335 | $1.39 \times 10^{-5}$ |
| HYPO | $8.23 \times 10^{-7}$ | 0.00491 |
| HYPER | $3.42 \times 10^{-5}$ | $5.04 \times 10^{-6}$ |

Table S4. Apparent BCECF lifetime summaries by experiment

| Experiment | Date | Condition | ROIs | Fields | Median lifetime (ns) | 25th–75th percentile (ns) |
|---|---|---|---|---|---|---|
| E1 | 2026-10-07 | WA | 30 | 9 | 3.704 | 3.656–3.790 |
| E1 | 2026-10-07 | SR | 24 | 5 | 4.001 | 3.929–4.091 |
| E1 | 2026-10-07 | CCCP | 24 | 4 | 3.233 | 3.090–3.651 |
| E2 | 2026-10-08 | WA | 16 | 10 | 3.702 | 3.635–3.823 |
| E2 | 2026-10-08 | SR | 23 | 8 | 3.872 | 3.697–4.038 |
| E2 | 2026-10-08 | CCCP | 11 | 8 | 3.358 | 3.194–3.494 |
| E3 | 2026-10-11 | WA | 40 | 10 | 3.773 | 3.675–3.844 |
| E3 | 2026-10-11 | SR | 21 | 7 | 4.117 | 4.027–4.284 |
| E3 | 2026-10-11 | CCCP | 27 | 7 | 3.512 | 3.138–3.599 |

All 216 ROIs are retained. Each value summarizes ROI estimates within one experimental series and condition at the reported 8.5–18.5-ns tail window. Interquartile ranges describe the distributions of ROI estimates. E1–E3 follow the archived experiment identifiers. SR–WA differences of medians are 0.298, 0.170, and 0.344 ns for E1–E3, respectively. Field and ROI counts describe sampling within these three experiments.

Table S5. Apparent BCECF lifetime sensitivity to optical support

| Experiment | Condition | Original ROIs | Retained ROIs | Fields | Median lifetime (ns) | 25th–75th percentile (ns) |
|---|---|---|---|---|---|---|
| E1 | CCCP | 24 | 18 | 4 | 3.248 | 3.073–3.599 |
| E1 | SR | 24 | 17 | 3 | 3.996 | 3.960–4.090 |
| E1 | WA | 30 | 15 | 5 | 3.672 | 3.644–3.774 |
| E2 | CCCP | 11 | 11 | 8 | 3.358 | 3.194–3.494 |
| E2 | SR | 23 | 22 | 8 | 3.869 | 3.683–4.037 |
| E2 | WA | 16 | 14 | 10 | 3.656 | 3.629–3.805 |
| E3 | CCCP | 27 | 1 | 1 | 3.594 | 3.594–3.594 |
| E3 | SR | 21 | 2 | 2 | 3.810 | 3.762–3.858 |
| E3 | WA | 40 | 2 | 2 | 3.841 | 3.760–3.923 |

The retrospective optical-support subset requires connected geometry, complete physically mapped dsRed coverage, accepted registration, positive local red support, and local photon-excess SNR $\geq 3$. Selection uses image-based annotations independently of fitted lifetime and its uncertainty. The subset retains 102 ROIs: 31 WA, 41 SR, and 30 CCCP. The full cohort remains the primary analysis. Five E3 ROIs meet all criteria and show the ordering WA > SR > CCCP. For the single retained E3 CCCP ROI, the median and quartiles coincide by definition. This subset analysis measures sensitivity to the documented optical support.

Table S6. Sensitivity of apparent BCECF lifetimes to the fitted tail window

| Window (ns) | Summary | WA median (ns) | SR median (ns) | CCCP median (ns) | SR–WA (ns) |
|---|---|---|---|---|---|
| 7.5–18.5 | Pooled | 3.711 | 3.760 | 3.404 | 0.049 |
| 7.5–18.5 | E1 | 3.741 | 3.726 | 3.279 | -0.015 |
| 7.5–18.5 | E2 | 3.592 | 3.744 | 3.524 | 0.153 |
| 7.5–18.5 | E3 | 3.761 | 4.073 | 3.459 | 0.312 |
| 8.5–17.5 | Pooled | 3.682 | 3.923 | 3.350 | 0.241 |
| 8.5–17.5 | E1 | 3.760 | 4.008 | 3.227 | 0.248 |
| 8.5–17.5 | E2 | 3.645 | 3.762 | 3.448 | 0.117 |
| 8.5–17.5 | E3 | 3.641 | 4.073 | 3.453 | 0.432 |
| 8.5–18.5 | Pooled | 3.726 | 4.016 | 3.314 | 0.290 |
| 8.5–18.5 | E1 | 3.704 | 4.001 | 3.233 | 0.298 |
| 8.5–18.5 | E2 | 3.702 | 3.872 | 3.358 | 0.170 |
| 8.5–18.5 | E3 | 3.773 | 4.117 | 3.512 | 0.344 |
| 8.5–19.5 | Pooled | 3.712 | 3.927 | 3.344 | 0.214 |
| 8.5–19.5 | E1 | 3.643 | 3.928 | 3.253 | 0.285 |
| 8.5–19.5 | E2 | 3.611 | 3.814 | 3.365 | 0.203 |
| 8.5–19.5 | E3 | 3.783 | 4.056 | 3.413 | 0.273 |
| 9.5–18.5 | Pooled | 3.670 | 3.744 | 3.219 | 0.075 |
| 9.5–18.5 | E1 | 3.638 | 3.831 | 3.241 | 0.192 |
| 9.5–18.5 | E2 | 3.829 | 3.708 | 3.212 | -0.121 |
| 9.5–18.5 | E3 | 3.660 | 3.708 | 3.227 | 0.047 |

The original window is 8.5–18.5 ns. Each alternative changes one boundary by 1 ns. All 216 ROI histograms are retained in every window, with unchanged phase, native bin widths, bin grouping, model, and lifetime search bounds. Pooled rows weight ROIs equally; experiment rows summarize ROIs within E1, E2, or E3. Differences are descriptive differences of medians. All fits remained finite and away from the search boundaries. Pooled ordering is SR > WA > CCCP in every window. At the experiment level, SR–WA is negative for E1 at 7.5–18.5 ns and E2 at 9.5–18.5 ns.

### Supplementary figure legends

**Figure S1. dsRed fluorescence in cells and isolated mitochondria.** G8 (G-8) is a mouse skeletal-muscle myoblast cell line; dsRed denotes the red fluorescent protein.

**(A–C)** Brightfield, dsRed fluorescence, and merged images of G8 cells.

**(D–F)** Corresponding images from a separate isolated mitochondrial preparation. dsRed is displayed in grayscale in B and E and as a magenta overlay on the brightfield image in C and F (Merge). Scale bars, 100 μm (micrometers) in A–C and 25 μm in D–F. These qualitative reference images show different organelles from the interference reflection microscopy (IRM) and fluorescence lifetime imaging (FLIM) examples. Processing and scale-bar provenance are described in Supplementary Methods.

**Figure S2. Numerical construction of the collective IRM spectrum.**

**(A)** Mean interference reflection microscopy (IRM) image, tetramethylrhodamine methyl ester (TMRM) reference image, and region of interest (ROI) for one mitochondrion under succinate-supported conditions in standard mannitol–sucrose isolation medium (HIM SR R03:160; also shown in Figure 1E). SR denotes succinate plus rotenone; R03:160 identifies the recording and ROI. The mask boundary was selected manually using overlaid TMRM and IRM images. The mask contains $N = 32$ native pixels; labels 1, 16, and 32 identify the three example pixels plotted in B. Scale bar, 0.3 μm (five recorded pixels).

**(B)** Registered intensities in camera counts (left) and detrended fractional-intensity traces in percent (right) over zero-based frames 0–383, the accepted 384-frame interval. For pixel i and frame k, $x_i[\mathrm{k}] = (I_i[\mathrm{k}] - \hat{I}_i[\mathrm{k}])/\mu_i$, where $I_i$ is registered IRM intensity, $\hat{I}_i$ is its fitted linear trend, and $\mu_i$ is its original interval mean; the right-hand traces show $100x_i$. All 32 pixels enter the calculation.

**(C)** Dimensionless, nonnegative spatial weights $w_i$, obtained from the TMRM reference image by subtracting the minimum of the complete image and normalizing the remaining intensities within the ROI. The weights sum to one and remain fixed throughout the interval.

**(D)** Weighted-mean spectrum $\mathrm{M(f)} = |\Sigma_i\, w_i Z_i(\mathrm{f})|^2$, exact individual-pixel contribution $\mathrm{D(f)} = \Sigma_i\, w_i^2 A_i(\mathrm{f})$, and collective spectrum $\mathrm{S(f)} = \mathrm{M(f)} - \mathrm{D(f)}$. Here f is frequency in hertz, $Z_i(\mathrm{f})$ is the one-sided, density-normalized Fourier coefficient of $x_i$, $A_i(\mathrm{f}) = |Z_i(\mathrm{f})|^2$ is that pixel’s autospectrum, and i runs over the N ROI pixels. Squared modulus, $|\cdot|^2$, gives spectral power. D contains the individual-pixel terms of M with their exact squared weights; subtraction leaves the signed cross terms between distinct pixels. Spectra calculated from fractional intensities are multiplied by $10^4$ for display in $\%^2\ \mathrm{Hz}^{-1}$. The corresponding 1–20-Hz integrals of M, D, and S are 0.02389647, 0.01489525, and 0.00900122 $\%^2$, respectively. The integral of S is C-IRM. These are the calculated outputs for the object used to illustrate the analysis schematically in Figure 1E.

**Figure S3. Normalized pixel relationships and collective contributions.** The same succinate-supported mitochondrion in standard mannitol–sucrose isolation medium (HIM SR R03:160) is used throughout and in Figures 1E, 3A, and S2. SR denotes succinate plus rotenone; R03:160 identifies the recording and region of interest (ROI). The ROI contains $N = 32$ native pixels, with pixel indices 1–32, and the analysis uses the accepted 384 frames (zero-based frames 0–383) and the 1–20-Hz band.

**(A)** ROI mask, matrix of normalized correlations between pixel pairs, and the correlations of pixel 16 with each of the other 31 pixels. Pair correlations are obtained by dividing each pixel’s Fourier coefficients by the square root of its own 1–20-Hz power before integrating the real cross-spectrum over that band. The coefficients therefore compare fluctuations on a common amplitude scale. They are dimensionless and use equal pixel-pair weights, without fluorescence weighting. Positive values indicate same-direction cofluctuation and negative values indicate opposing fluctuations. White diagonal cells exclude self-correlations. The pixel-level quantity $\rho$ is the mean correlation of that pixel with the other $N - 1$ ROI pixels; the ROI-level $\rho$ is the mean over all distinct pixel pairs. In the right-hand plot, each blue point is one correlation involving pixel 16, and the orange line is their mean, 0.01843768 (displayed as 0.018438).

**(B)** Blue bars show the scaled contribution $Q_i$ of each pixel, obtained by exact subtraction of individual-pixel terms; orange open circles show the same quantity calculated by independently summing its cross terms with other pixels. $Q_i$ retains fluctuation amplitudes and fixed TMRM-derived fluorescence weights, which are nonnegative and sum to one; TMRM is tetramethylrhodamine methyl ester. Multiplication by N scales the per-pixel contribution so that its arithmetic mean equals C-IRM:

$(1/N)\Sigma_i Q_i = B(0) = 0.00900122\ \%^2$, where i indexes ROI pixels. B(0) is the zero-lag value of the cosine-transform lag representation of the signed collective spectrum and equals C-IRM in $\%^2$. Both Q and B(0) have units of $\%^2$. Agreement of the bars and circles verifies the equivalence of the two numerical constructions.

**Figure S4. Complementary analyses of mitochondrial fluorescence.**
BCECF is a pH-sensitive fluorescent probe. Conditions throughout are baseline without added respiratory substrate or inhibitor (WA, blue), succinate-supported with complex I inhibited by rotenone (SR, orange), and uncoupling after SR pretreatment (CCCP, gray). HIM denotes the standard mannitol–sucrose isolation medium.

**(A)** Observed BCECF fluorescence decays and monoexponential tail fits with a constant background for the three image-selected objects in Figure 4A. From left to right, the acquisition identifiers are 0810_WA_06_M01, 0810_SR_16_M01, and 0810_CCCP_28_M02. Fits used a Poisson likelihood over 8.5–18.5 ns after the field-wide fluorescence peak; ns denotes nanoseconds. Dots and curves show observed and fitted photon counts divided by the actual histogram-bin widths, giving photon counts per nanosecond. The apparent tail lifetimes, $\tau$, are 3.81, 3.61, and 3.42 ns, based on 269, 2,309, and 945 photons in the fitted interval, respectively. Their conditional 95% profile-likelihood intervals are 2.66–4.66, 3.15–3.84, and 2.67–4.06 ns. The decay plots share the 0–750 counts-per-nanosecond range. Examples were selected on image quality before lifetime inspection and illustrate individual fits; estimates and intervals refer to the stated model and fitting window.

**(B)** Signed Poisson deviance residuals for the fits in A. Positive values indicate more observed photons than predicted, and negative values indicate fewer; the horizontal line marks zero. Residuals are dimensionless and share the −3.5 to 3.5 range. Their calculation is defined in Supplementary Methods.

**(C)** Photon-delay structure across mitochondria, summarized using a separate descriptor of the same cohort’s photon records. Each dot represents one of 216 mitochondrial regions of interest (ROIs) from three independent HIM experiments: 86 WA, 68 SR, and 62 CCCP; N denotes the ROI count. $H_{\mathrm{ROI}}$ is the corrected squared Fourier-amplitude descriptor obtained after pooling and centering photon delays within each ROI. Photon delay is the detection delay within the excitation cycle, measured in nanoseconds; acquisition time locates each photon within the raster scan. The expected squared amplitude obtained by permuting photon delays over their fixed acquisition times is subtracted. The dashed line marks this zero reference, and negative values fall below the permutation expectation. Mean $H_{\mathrm{ROI}}$ is the arithmetic mean of each ROI’s twenty descriptor values at frequency coordinates 0.5, 1.5, …, 19.5 Hz. Colored horizontal bars show pooled ROI means; gray vertical bars show the interquartile range (IQR). $H_{\mathrm{ROI}}$ is expressed in $\mathrm{ns}^2$, with ordinate labels in units of $10^{-3}\ \mathrm{ns}^2$. The inverse hyperbolic sine display has a linear-width parameter of $0.002\ \mathrm{ns}^2$; tick labels remain in the original units, and all 102 negative ROI means are retained. Pooled means are $1.78 \times 10^{-3}$, $7.63 \times 10^{-3}$, and $2.91 \times 10^{-3}\ \mathrm{ns}^2$ for WA, SR, and CCCP, respectively. Raster scanning couples spatial position to acquisition time: this descriptor characterizes scan-encoded photon-delay structure, not a temporal pH spectrum. Apparent-lifetime distributions and field-level descriptors are shown in Figure 4B and C, respectively; experiment-specific lifetime medians are reported in Table S4. Calculations are detailed in Supplementary Methods.

**Figure S5. Collective IRM signal from recordings acquired without TMRM.**

The collective IRM signal (C-IRM), defined as the signed 1–20-Hz integral of the collective IRM spectrum, is shown for HIM, ISO, HYPO, and HYPER. WA, baseline without added respiratory substrate or inhibitor; SR, succinate plus rotenone; CCCP, uncoupling after SR pretreatment. WA is blue, SR orange, and CCCP gray. Small points represent individual ROIs, and open circles indicate recording means. The number below each condition label gives the ROI count. Horizontal black bars are arithmetic means of three recording means, with equal weight per recording. ROI counts for WA/SR/CCCP are 560/183/509 in HIM, 655/661/242 in ISO, 588/740/499 in HYPO, and 728/633/787 in HYPER. Every group contains three source recordings. The control dataset was acquired without TMRM and represents three independent mitochondrial isolations.

ROIs were defined from the mean IRM image and used equal pixel weights. The shared inverse-hyperbolic-sine (asinh) axis has a linear width of $0.002\ \%^2$ and limits of $-0.04$ to $2.25\ \%^2$; all 659 negative C-IRM values are retained. No independent reference signal is subtracted. The display follows the recording assignments described in Supplementary Methods and contains 36 distinct source recordings and 6,785 ROIs.

Mean C-IRM under CCCP is lower than under both WA and SR in every medium. The direction of the SR–WA difference in mean C-IRM agrees with the main dataset in all four media. The figure is descriptive, without hypothesis tests, P values, or significance brackets.

Figure S1

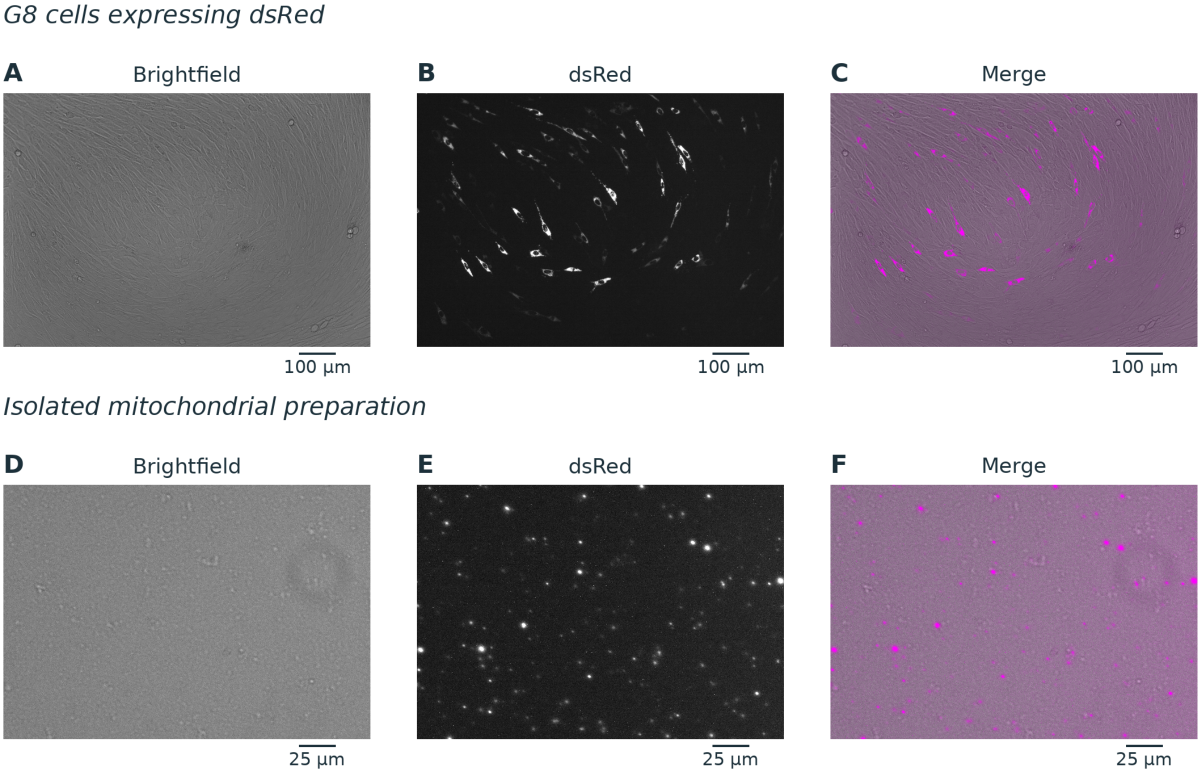

G8 cells expressing dsRed
A Brightfield
100 µm
B dsRed
100 µm
C Merge
100 µm
Isolated mitochondrial preparation
D Brightfield
25 µm
E dsRed
25 µm
F Merge
25 µm

Figure S2

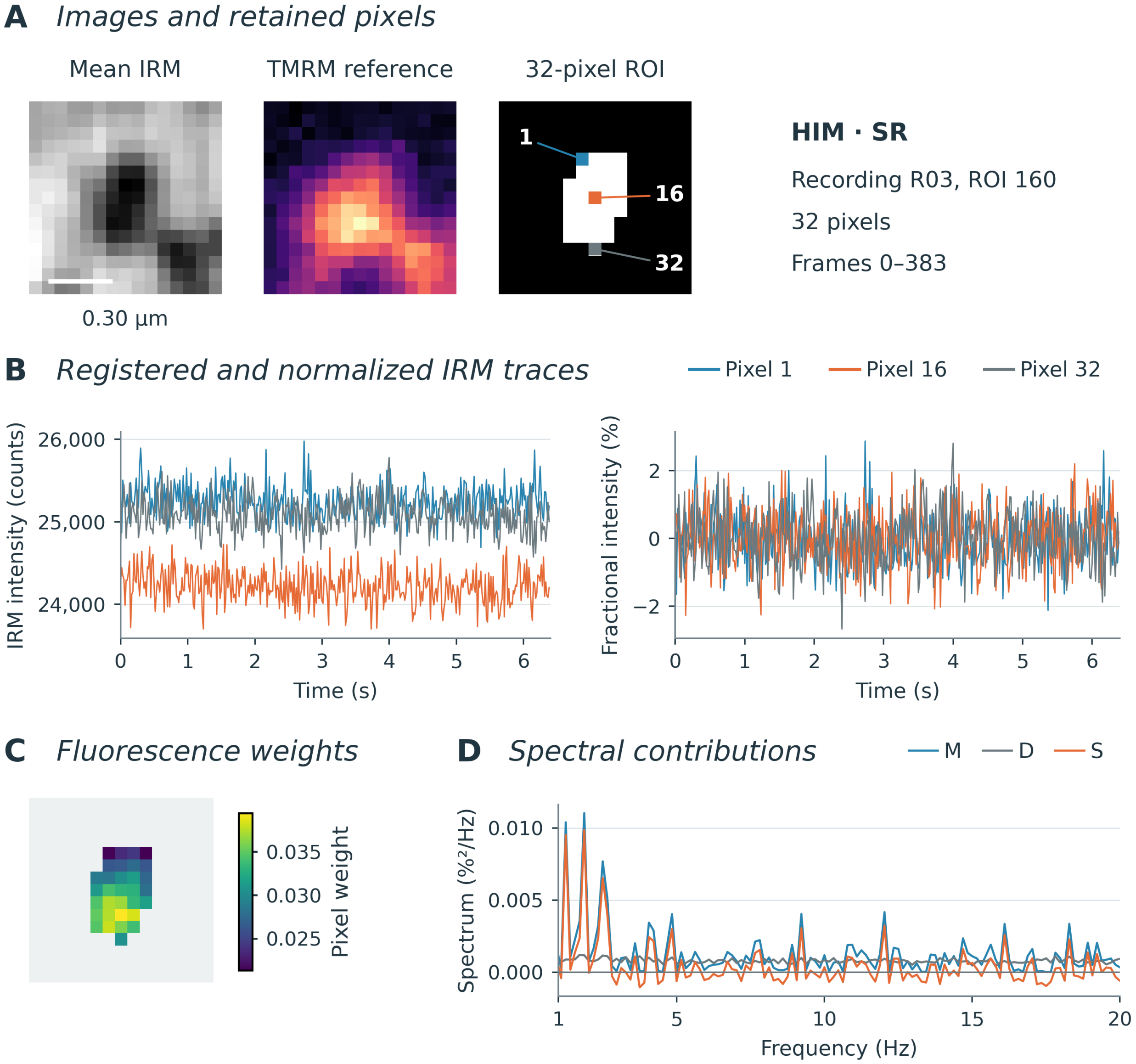

A Images and retained pixels
Mean IRM
0.30 µm
TMRM reference
32-pixel ROI
1
16
32
HIM · SR
Recording R03, ROI 160
32 pixels
Frames 0–383
B Registered and normalized IRM traces
Pixel 1
Pixel 16
Pixel 32
IRM intensity (counts)
26,000
25,000
24,000
0 1 2 3 4 5 6
Time (s)
Fractional intensity (%)
2
0
−2
0 1 2 3 4 5 6
Time (s)
C Fluorescence weights
0.035
0.030
0.025
Pixel weight
D Spectral contributions
M
D
S
Spectrum ($\%^2$/Hz)
0.010
0.005
0.000
1 5 10 15 20
Frequency (Hz)

Figure S3

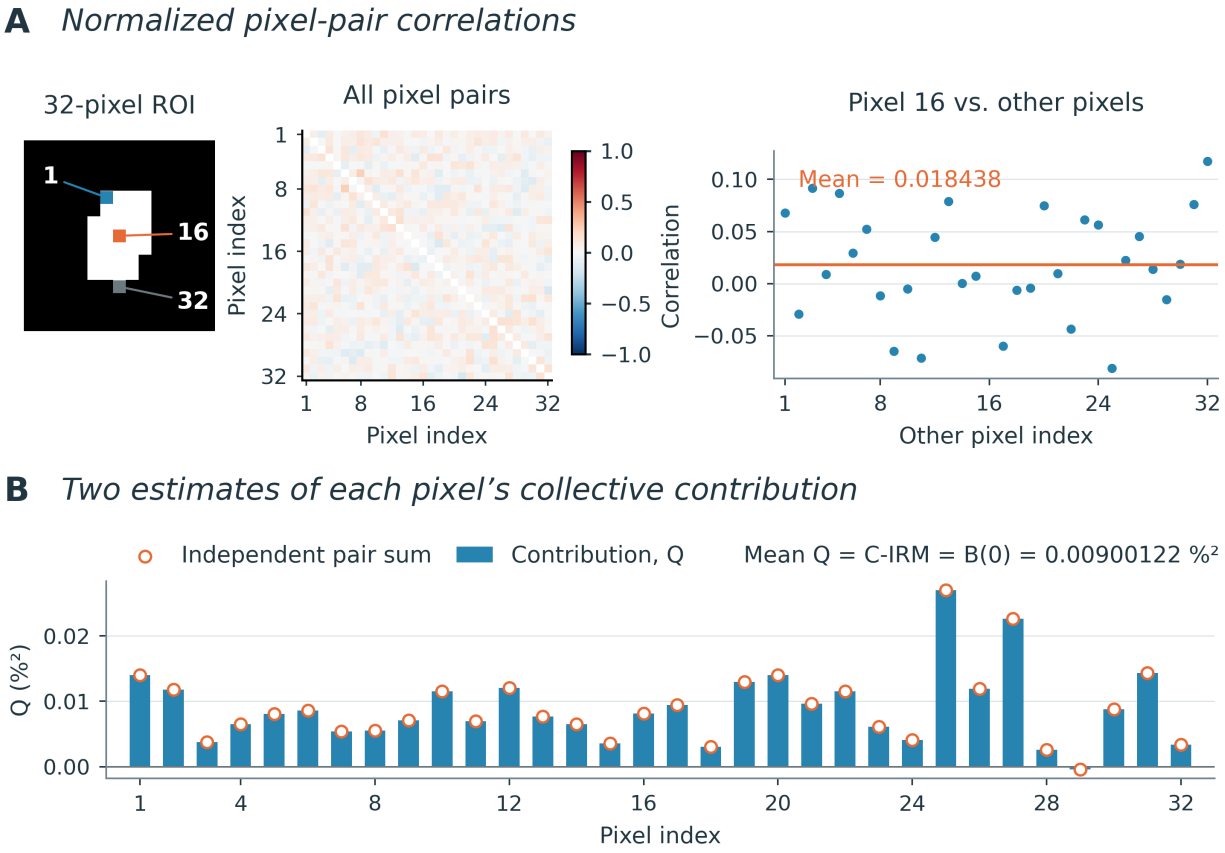

A Normalized pixel-pair correlations
32-pixel ROI
1
16
32
All pixel pairs
Pixel index
1
8
16
24
32
1 8 16 24 32
Pixel index
1.0
0.5
0.0
−0.5
−1.0
Pixel 16 vs. other pixels
Correlation
0.10
0.05
0.00
−0.05
Mean = 0.018438
1 8 16 24 32
Other pixel index
B Two estimates of each pixel’s collective contribution
Independent pair sum
Contribution, Q
Mean Q = C-IRM = B(0) = 0.00900122 $\%^2$
Q ($\%^2$)
0.02
0.01
0.00
1 4 8 12 16 20 24 28 32
Pixel index

Figure S4

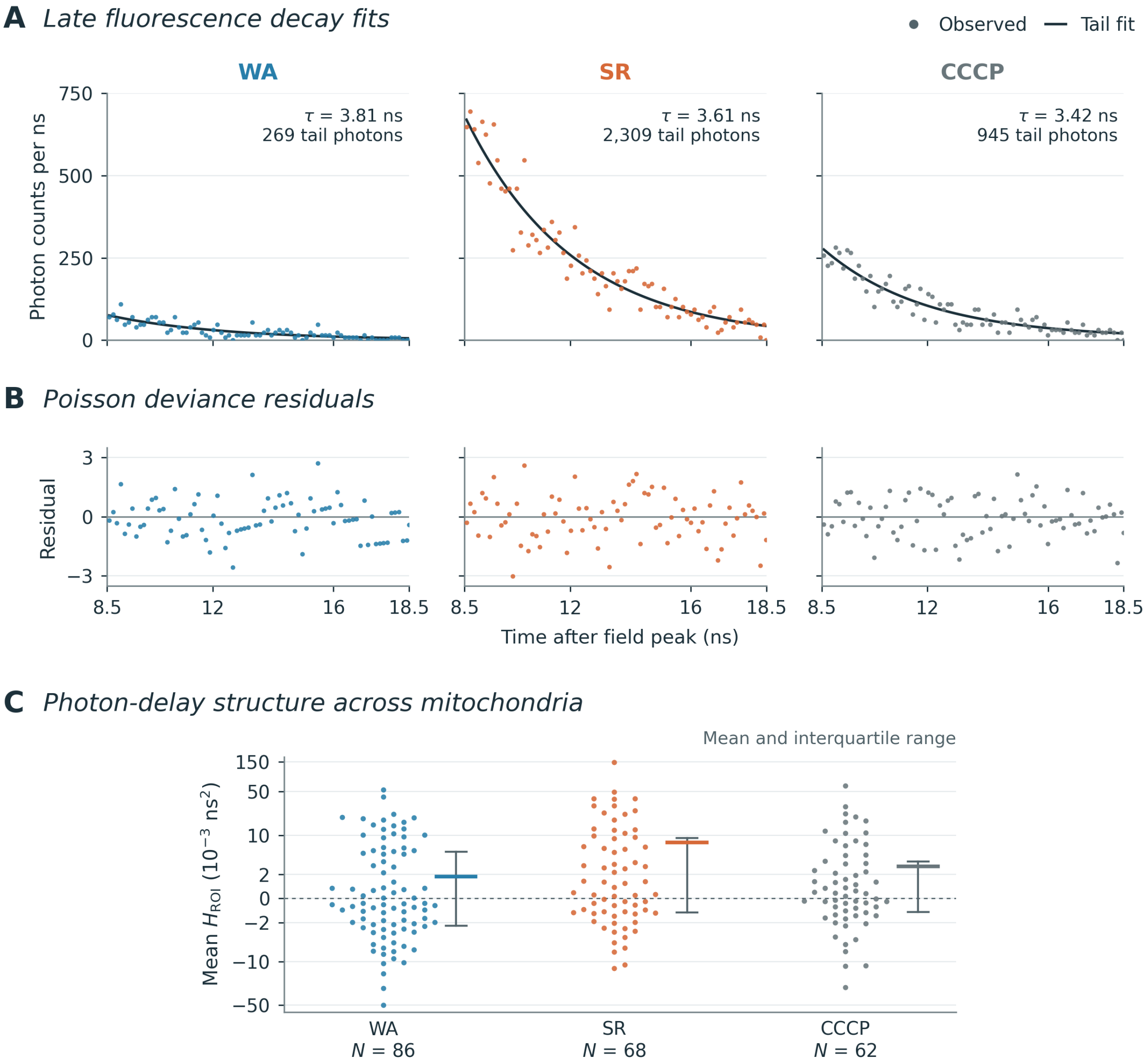


A Late fluorescence decay fits
Observed
Tail fit
WA
SR
CCCP
Photon counts per ns
750
500
250
0
$\tau$ = 3.81 ns
269 tail photons
$\tau$ = 3.61 ns
2,309 tail photons
$\tau$ = 3.42 ns
945 tail photons
B Poisson deviance residuals
Residual
3
0
−3
8.5 12 16 18.5
8.5 12 16 18.5
8.5 12 16 18.5
Time after field peak (ns)
C Photon-delay structure across mitochondria
Mean and interquartile range
Mean $H_{ROI}$ ($10^{-3}$ $ns^2$)
150
50
10
2
0
−2
−10
−50
WA
$N$ = 86
SR
$N$ = 68
CCCP
$N$ = 62

Figure S5

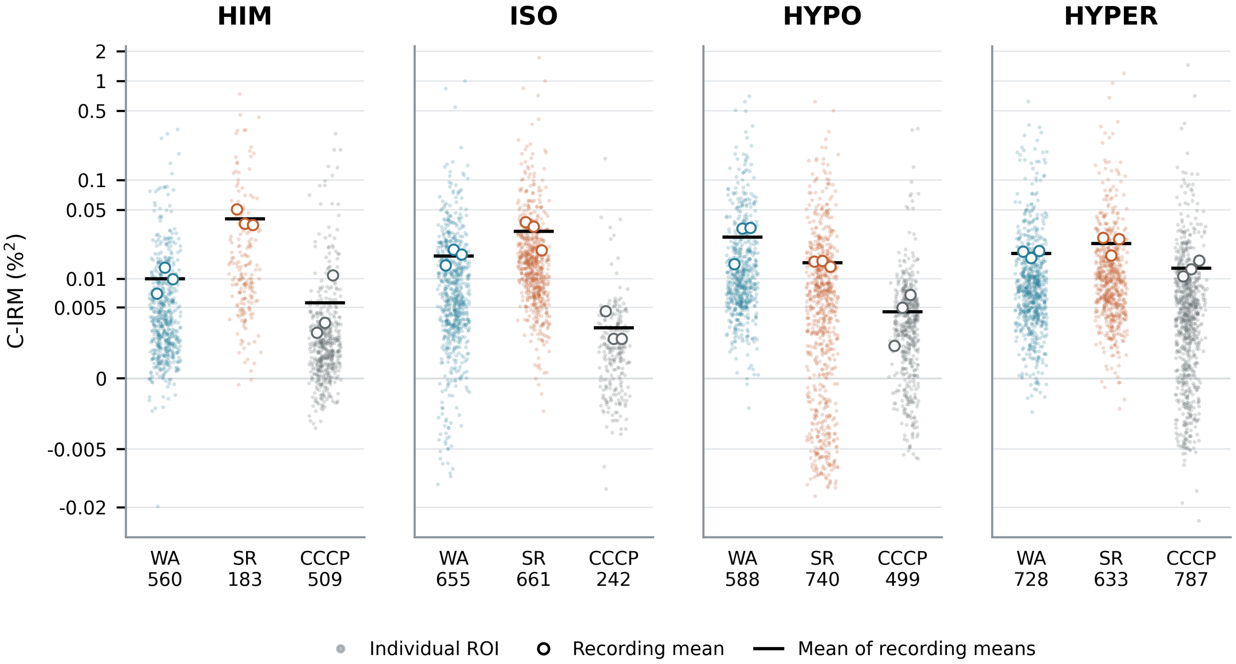


Small points show individual ROIs, open circles show recording means, and horizontal bars give equal weight to each recording. Full sampling, analysis, and provenance details are provided in the Figure S5 legend and Supplementary Methods.
